# Neural representations of cognition in Broca’s area

**DOI:** 10.64898/2026.12.07.772117

**Authors:** Erin M. Kunz, Sasidhar Madugula, Alessandro M. Vargas, Hannah Cui, Alisa D. Levin, Donald T. Avansino, Foram B. Kamdar, Christina Vo, Akansha Singh, Ryan Z. Wang, Erxiao Wang, Yuhan Zhang, Leigh R. Hochberg, Cory Shain, Shaul Druckmann, Jaimie M. Henderson, Francis R. Willett

**Affiliations:** Department of Neurosurgery, Stanford University, Stanford, CA, USA; Wu Tsai Neurosciences Institute, Stanford University, Stanford, CA, USA; Department of Electrical Engineering, Stanford University, Stanford, CA, USA; Department of Computer Science, Stanford University, Stanford, CA, USA; Department of Bioengineering, Stanford University, Stanford, CA, USA; Department of Linguistics, Stanford University, Stanford, CA, USA; School of Engineering and Carney Institute for Brain Science, Brown University, Providence, RI, USA; VA Center for Neurorestoration and Neurotechnology, Office of Research and Development, VA Providence Healthcare System, Providence, RI, USA; Center for Neurotechnology and Neurorecovery, Department of Neurology, Neuroscience Institute, Mass General Brigham, Harvard Medical School, Boston, MA, USA; Department of Neurobiology, Stanford University, Stanford, CA, USA; Department of Psychiatry and Behavioral Sciences, Stanford University, Stanford, CA, USA ¹Z Bio-X Institute, Stanford University, Stanford, CA, USA; Bio-X Institute, Stanford University, Stanford, CA, USA

## Abstract

Broca’s area has been linked to speech and language for more than a century, yet lesions confined there rarely result in lasting speech deficits. To clarify its role, we deeply sampled multiunit spiking activity from Broca’s area in two BrainGate2 clinical trial participants. During spoken repetition, activity carried little information about single words (even in language-responsive sites), although it was sometimes selective for whole sentences. When participants instead produced words via different linguistic operations (e.g., rhyming, solving analogies), activity strongly encoded the operation but not the word. Nonlinguistic operations, such as reversing melodies, were also represented in language-responsive sites. Broca’s area may therefore contribute to language by supporting cognitive operations that generate and manipulate words, rather than by articulating or planning individual words themselves.

## Introduction

Broca’s area, defined here as the pars opercularis and pars triangularis of the inferior frontal gyrus (IFG) (*1*), has traditionally been considered critical for speech and language production (*2*). Yet what exactly it contributes to these functions remains unclear. On the one hand, various models have implicated IFG in several stages of word production, from lexical processing to the construction of articulatory plans ( *3–7*), and some intracranial recordings from Broca’s area show neural tuning to phonemes and articulatory gestures (8, 9). On the other hand, damage or resection confined to Broca’s area often has limited long-term effects on speech production, and persistent Broca’s aphasia is generally caused by lesions extending beyond it (*10–13*).

Beyond articulation, Broca’s area has also been proposed to be involved in combining words into larger structures, supporting syntax and sentence meaning (14–17). Consistent with this, stimulating Broca’s area can disrupt syntactic processing while sparing simpler speech (18, 19), and intracranial recordings have linked IFG activity to linguistic transformations and information transfer across the speech network (*20*, *21*). Finally, other accounts posit more general involvement in cognitive control that go beyond just language, including selection among competing alternatives, working memory, hierarchical sequencing, and representing task goals (*22–28*). Debate also continues around how these functions might intermix within Broca’s area, with recent data suggesting that the contribution of Broca’s area to language is confined to person-specific subregions that belong to a “language network” (29, 30).

We examined these accounts of Broca’s area using two approaches. First, we recorded neural activity at single-neuron resolution using microelectrode arrays placed in Broca’s area of two participants in the BrainGate2 pilot clinical trial. Despite decades of study, neural ensemble recordings from Broca’s area still remain sparse. Such recordings complement lower-resolution methods like fMRI and ECoG by revealing representational structure that is obscured by spatial averaging, providing more direct evidence of the kind of information processed in Broca’s area. Second, many studies have focused on only certain aspects of speech, language, and cognition, making it difficult to compare the relative strength of each type of information within the same sites and participants. We therefore deeply sampled neural activity from the same sites across diverse speech, language, and cognitive tasks. Specifically, we measured the selectivity of neural population activity for phonemes, words, and sentences in a read-and-repeat task, and for linguistic and nonlinguistic cognitive operations including analogy solving, rhyming, arithmetic, and melody reversal.

If Broca’s area contributes to articulation or speech planning (*3*, *5*, *7*), then its activity should strongly distinguish individual phonemes and words. If it instead supports syntax, or the unification of words into larger structures (14–16), its activity should be more sensitive to sentence-level structure than to individual words. And if it participates more broadly in selection or cognitive control ( *22*, *23*, *31*, *32*) its activity should strongly reflect the cognitive operation being performed, even in nonlinguistic tasks. On the other hand, if the contribution of Broca’s area to language is confined to a strictly domain-specific language network (29, 30, 33), then language-responsive sites in Broca’s area should not show tuning to nonlinguistic cognitive operations.

We found that activity in Broca’s area carried little information about individually produced phonemes or words (even at language-responsive sites), although it carried sentence-level information in one participant. Instead, in both participants, it consistently encoded the linguistic operations used to generate a word. Surprisingly, the same sites also distinguished between nonlinguistic operations, arguing against a strict separation of language and nonlinguistic cognition. Taken together, these results suggest that Broca’s area contributes non-exclusively to language by supporting the cognitive operations that generate, manipulate, and combine words, as opposed to articulating or planning the words themselves.

## Broca’s area lacks tuning to phoneme and word production, but can represent whole sentences

Two participants (T12 and T20) with severe dysarthria due to amyotrophic lateral sclerosis (ALS) had microelectrode arrays placed in Broca’s area and ventral premotor cortex (areas 44 and 45 in the inferior frontal gyrus, and premotor area 6v in the precentral gyrus; Fig. 1A,B). Cortical areas were estimated using the Human Connectome Project cortical parcellation procedure applied to presurgical neuroimaging data; array placement and complementary functional localization are shown for T12 (Fig. S1A–C) and T20 (Fig. S1D–G). To assess neural representations during speech planning and production, participants performed an instructed-delay task in which they prepared to produce phonemes, words, or sentences prompted on a screen, and then attempted to speak them after a go cue (Fig. 1C).

**Figure 1.**
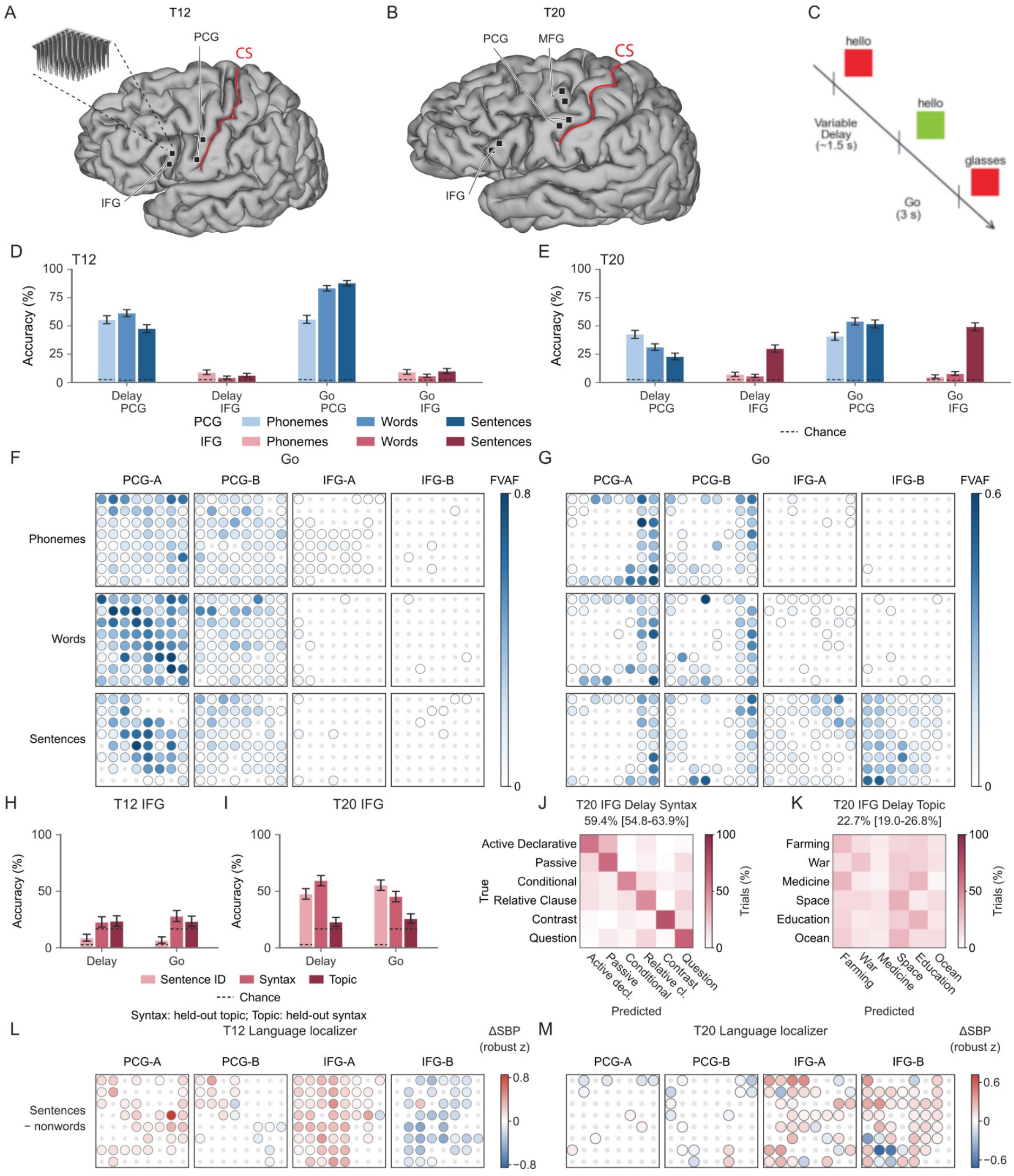
Broca’s area represents sentence identity in T20 despite limited phoneme and word information. (A,B) Array locations on MRI anatomy (T12, A; T20, B). CS, central sulcus; PCG, precentral gyrus; IFG, inferior frontal gyrus; MFG, middle frontal gyrus. Array labels A/B denote inferior/superior arrays. (C) Instructed-delay phoneme, word, and sentence production. (D,E) Cross-validated naive Bayes decoding from whole-epoch activity in T12 and T20. Dashed lines indicate chance: 1/39 for phonemes, 1/50 for words, and 1/39 (T12) or 1/40 (T20) for sentences. (F,G) Go-period fraction of variance accounted for (FVAF) by condition identity per channel. Circles indicate positive FVAF (one-sided label-shuffle permutation test; uncorrected P < 0.05). (H,I) Cross-validated sentence-identity, syntax, and topic decoding in T12 and T20; chance, 1/36 for identity and 1/6 for syntax/topic. (J,K) T20 IFG delay-period confusion matrices for syntax and topic. Black lines and brackets denote 95% Clopper–Pearson binomial confidence intervals across held-out trials. (L,M) T12 and T20 language-localizer responses. Shading indicates sentences-minus-nonwords modulation in robust-z spike-band power; circles mark significant differences (two-sided, equal-variance two-sample t-test; uncorrected P < 0.001).

We used a simple naive Bayes classifier applied to a window of neural population activity, spanning either the entire preparatory or go period, to decode phoneme, word or sentence identity. Neural activity was quantified using spike band power, which is a measure of local (multiunit) neural spiking activity at each electrode (see materials and methods). We found that phoneme and word identity decoding from Broca’s area was weak during both preparation and attempted production, with accuracies ranging from 4.2% to 9.1%, compared with chance levels of 2.6% for phonemes and 2.0% for words. In contrast, phoneme and word decoding was strong in the ventral premotor cortex (31-83%, Fig. 1D,E), consistent with prior work (34). Sentence identity was also weakly decoded from IFG in T12, reaching only 6.2% during delay and 10.0% during attempted speech (chance=2.6%). However, T20’s IFG arrays decoded sentence identity with 29.9% accuracy during delay and 49.2% during attempted speech. Electrode-level maps of the fraction of variance accounted for (FVAF) by item identity showed the same pattern during attempted speech, including stronger sentence tuning in T20’s IFG (Fig. 1F, G). Activity increases relative to baseline also showed similar patterns (Fig. S2).

The dissociation between tuning to sentences vs. single words in T20 suggests that Broca’s area might encode higher-level linguistic features, such as syntax, rather than articulatory or phonetic content. To characterize these sentence-level representations further, we designed a task comprising 36 sentences that factorially combined six syntactic structures with six semantic topics. During the delay period, T20’s IFG arrays decoded sentence identity with 47.6% accuracy, syntactic category with 59.4% accuracy (when semantic topics were held out), and semantic topic with 22.7% accuracy (when syntactic categories were held out), above chance levels of 2.8% for sentence identity and 16.7% for syntactic or topic category (Fig. 1I–K). Decoding accuracies were similar during attempted speech (Fig. 1I). Consistent with results from the original task, T12’s IFG arrays showed weak decoding in the follow-up task as well (Fig. 1H; Fig. S3 shows full confusion matrices).

One hypothesis for the discrepancy between T12 and T20 is that T20’s arrays were placed in language-responsive subregions of Broca’s area (i.e., in sites belonging to the “language network”), while T12’s arrays were not. We administered a language-localizer task that contrasts neural responses to reading sentences vs. nonword sequences and is known to reliably recover the language network (*29*). As expected, both of T20’s IFG arrays showed greater activation to reading sentences as opposed to nonwords (Fig. 1L,M). Interestingly however, one of T12’s arrays also showed greater activation for reading sentences, despite weak sentence decoding during attempted speech. Thus, neural ensemble responsiveness to the language localizer task does not necessarily imply strong neural tuning to sentences. Across participants, three of the four IFG arrays were language-responsive, and all four showed little modulation on a separate spatial working memory localizer for the multiple-demand network (Fig. S1). These findings make array placement outside the language network an unlikely explanation for the weak single-word tuning observed in both participants.

## Broca’s area represents linguistic operations

The weak phoneme and word tuning observed above suggest that Broca’s area is not directly involved in speech production or articulatory planning. Given prior work proposing roles for IFG in cognitive control, such as selecting among competing verbal responses (*22*) and maintaining task rules (28), we hypothesized that IFG might instead represent linguistic operations used to generate words as opposed to the words themselves. We designed a task in which participants inferred the relevant operation from an initial example prompt–answer pair and then applied it to a new prompt. The six operations were semantic analogy, verb conjugation, rhyme generation, Pig Latin transformation, repetition, and picture naming (Fig. 2A–B). This Multi-Operation Linguistic Task (MOLT) factorially crossed the six operations with six spoken response words, allowing operation and word identity to be assessed independently.

**Figure 2.**
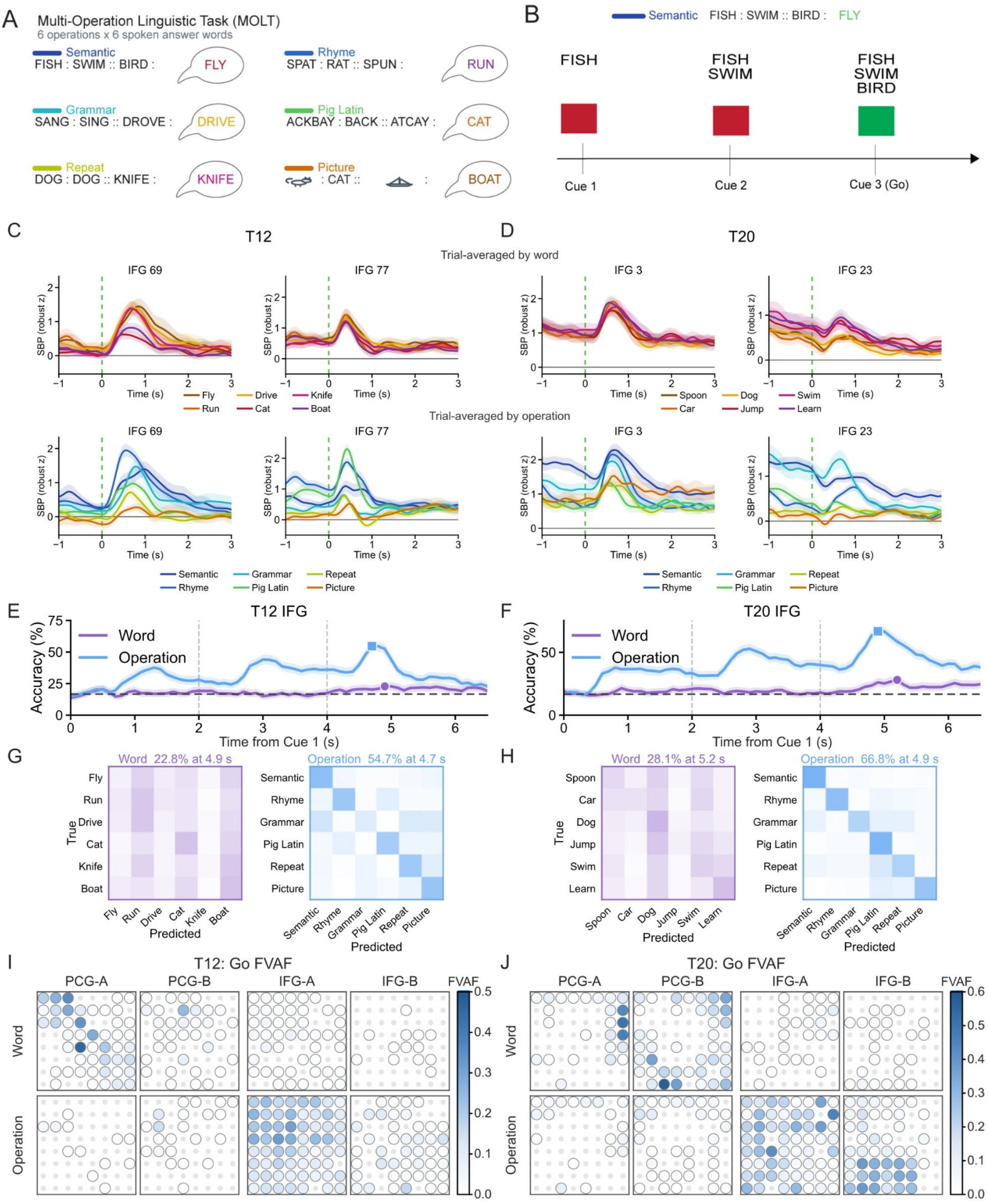
IFG preferentially represents linguistic operations. (A) Multi-Operation Linguistic Task (MOLT), crossing six operations and six spoken answers. (B) Semantic-analogy example: two cues established a relationship; a third provided the target. Participants spoke the answer and pressed a button upon completion. (C,D) Example-channel spike-band power in T12 and T20, grouped by answer or operation. Lines show condition means; shading indicates pointwise 95% Student-t confidence intervals across trials. (E,F) Cross-validated word and operation decoding from T12 and T20 IFG using 500-ms windows stepped every 100 ms. Shading indicates exact 95% Clopper–Pearson binomial confidence intervals across pooled held-out predictions; dashed lines indicate chance (16.7%). (G,H) Row-normalized confusion matrices for T12 and T20 at peak decoding windows for word (left) and operation (right). (I,J) Fraction of variance accounted for (FVAF) by word (top) and operation (bottom) per channel in T12 and T20, estimated by cross-validated class-mean prediction over the complete Go epoch. Circles mark significant positive FVAF (one-sided label-shuffle permutation test; uncorrected P < 0.05).

Consistent with our hypothesis, operation-decoding accuracy in IFG peaked at 54.7% in T12 and 66.8% in T20, whereas word-decoding accuracy peaked at 22.8% and 28.1% (chance, 16.7%; Fig. 2C–H). Operation information emerged before the Go cue and peaked afterward, indicating that it was not exclusively related to speech production. Area 6v showed the opposite pattern, decoding words more accurately than operations: word decoding reached 70.7% in T12 and 80.4% in T20, compared with operation-decoding accuracies of 44.0% and 48.4% (Fig. S4A–D). Per-channel maps of fraction of variance accounted for by operation and word further supported a stark distinction between IFG and premotor cortex (Fig. 2I,J). Population traces showed mean modulation relative to baseline in PCG (Fig. S4E,F) and IFG (Fig. S4G,H). Operation tuning in Broca’s area was unlikely to reflect a generic difficulty-related increase in activity, as response times were similar across conditions, suggesting broadly matched difficulty (Fig. S5A). Moreover, the neural representation of operation was high-dimensional, spanning more than five cross-validated principal components, further arguing against a unitary difficulty-related explanation (Fig. S5B).

## A structured neural representation of linguistic operations in Broca’s area

The MOLT task above demonstrates that neural activity in Broca’s area can distinguish among six very different linguistic operations. We next investigated whether Broca’s area makes finer-grained distinctions between linguistic operations (e.g., generating antonyms vs. synonyms). If Broca’s area is directly involved in these linguistic computations, its activity should distinguish even closely related operations, such as generating synonyms and antonyms, while reflecting the similarities among operations that share computational demands. Such structure would be harder to explain by task difficulty, arousal, or attention alone and would strengthen the case for a direct contribution to linguistic computation. To test this, we implemented a task in which T12 and T20 produced spoken responses across 23 finer-grained linguistic operations, with a unique stimulus presented on every trial. These operations spanned seven linguistic families: phonology, morphology, grammar, syntax, image captioning, semantics, and word generation (Fig. S6), allowing us to examine distinctions both within and across families, and to determine which families Broca’s area is most strongly tuned to.

We analyzed neural activity 0.5–1.5 s after the Go cue to capture peak activity related to the linguistic computation while minimizing the influence of differences in response duration. During this window, IFG population activity distinguished the individual operations with 55% accuracy in both T12 and T20, substantially above the 4.3% chance level (Fig. 3A,B). Individual operations remained distinguishable within most linguistic families, including closely related transformations such as antonym or synonym word retrieval (Fig. 3C,D). Thus, IFG selectivity extended to fine-grained distinctions within linguistic families, with varying resolution across families. At the level of individual electrodes, neural tuning to operations was spatially distributed and overlapping, with electrodes differentiating operations from multiple linguistic families interspersed throughout the arrays (Fig. S7). Interestingly, Broca’s area exhibited stronger distinctions between syntactic, semantic and generation operations, and weaker distinctions between phonemic, morphemic and grammatical manipulations of single words (Fig. 3C-D), implicating Broca’s area in higher-level linguistic operations (and consistent with its lack of phoneme and word tuning during production).

**Figure 3.**
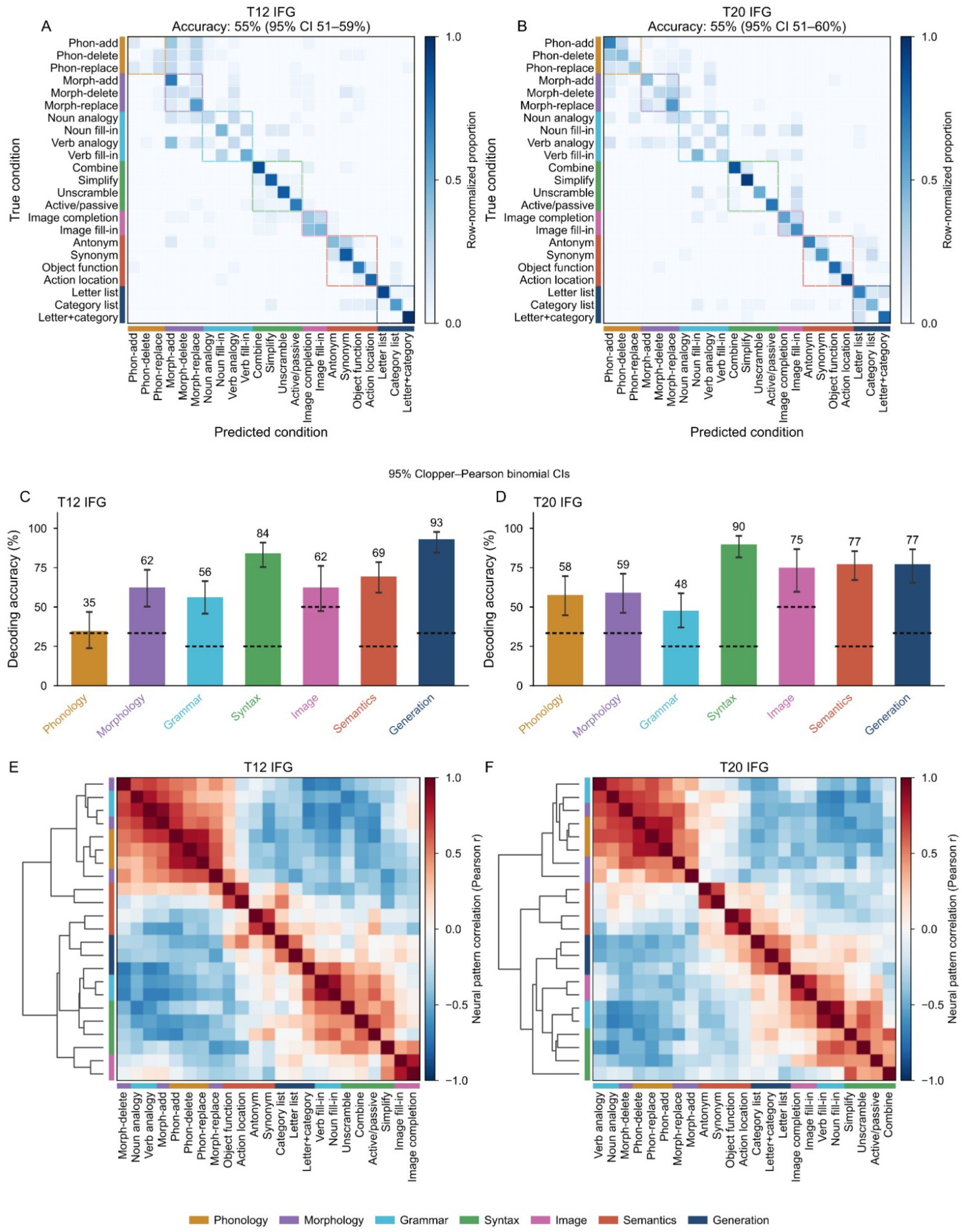
Structured representations of linguistic operations in IFG. (A, B) Row-normalized confusion matrices for cross-validated decoding of 23 spoken linguistic operations from IFG activity in T12 IFG (A) and T20 IFG (B). Rows indicate true operations and columns predicted operations. Colored strips and outlined diagonal blocks identify seven defined linguistic “families.” (C, D) Decoding of operation identity separately within each linguistic family for T12 (C) and T20 (D). Error bars show 95% Clopper–Pearson binomial confidence intervals. Dotted horizontal lines denote chance for each family. ( E, F) Representational similarity and hierarchical clustering of linguistic operations in T12 (E) and T20 (F). Each matrix shows pairwise correlations between the population activity patterns associated with individual operations after subtracting the mean pattern across all operations. Hierarchical clustering groups operations according to the similarity of their correlation profiles, with rows and columns ordered accordingly. Colored strips indicate the predefined linguistic families. A correspondence between the linguistic families and hierarchical clustering indicates that the neural code for operations is organized by linguistic function.

Beyond simply distinguishing individual operations, IFG population patterns also exhibited a structured neural geometry consistent with the task-defined linguistic families. In both participants, activity patterns were more similar for operations within the same family than for operations from different families (T12: mean r=0.36 within versus –0.09 between families; T20: r=0.37 versus –0.10; Fig. 3E,F), indicating that neural representations are partially shared for similar operations. At a finer scale, some similarities crossing family boundaries also reflected plausible shared computations. For example, noun pluralization and verb conjugation analogies clustered with morphological transformations, consistent with their reliance on applying a learned morphological rule.

## Broca’s area is tuned to diverse cognitive operations beyond language

Having identified fine-grained representations of linguistic operations in Broca’s area, we next asked whether this neural tuning also extends to nonlinguistic cognitive operations. If language-responsive sites are strictly specific to language (29), then we should observe no tuning to nonlinguistic operations in the 3 language responsive arrays. To test this, T12 and T20 performed seven intermixed cognitive tasks: spatial working memory, visual search, mental rotation, abstract reasoning, auditory working memory, melody reversal, and arithmetic (Fig. 4A,B). Neural activity exhibited task-dependent temporal profiles across the arrays, with the timing and magnitude of activity varying across tasks (Fig. 4C,D). Population activity reliably distinguished the ongoing task. Decoding during the 2 s preceding the button push reached accuracies of 55.2% in T12 and 84.4% in T20, substantially above the 14.3% chance level (approximate 95% CIs: 49.3–61.0% and 79.7–88.4%, respectively; Fig. 4E,F). Channels exhibiting task-related activity were distributed throughout the arrays in both participants (Fig. 4G-J). These findings demonstrate that population activity in Broca’s area is not limited to language and differentiates a diverse range of cognitive tasks, even in language-responsive sites.

**Figure 4.**
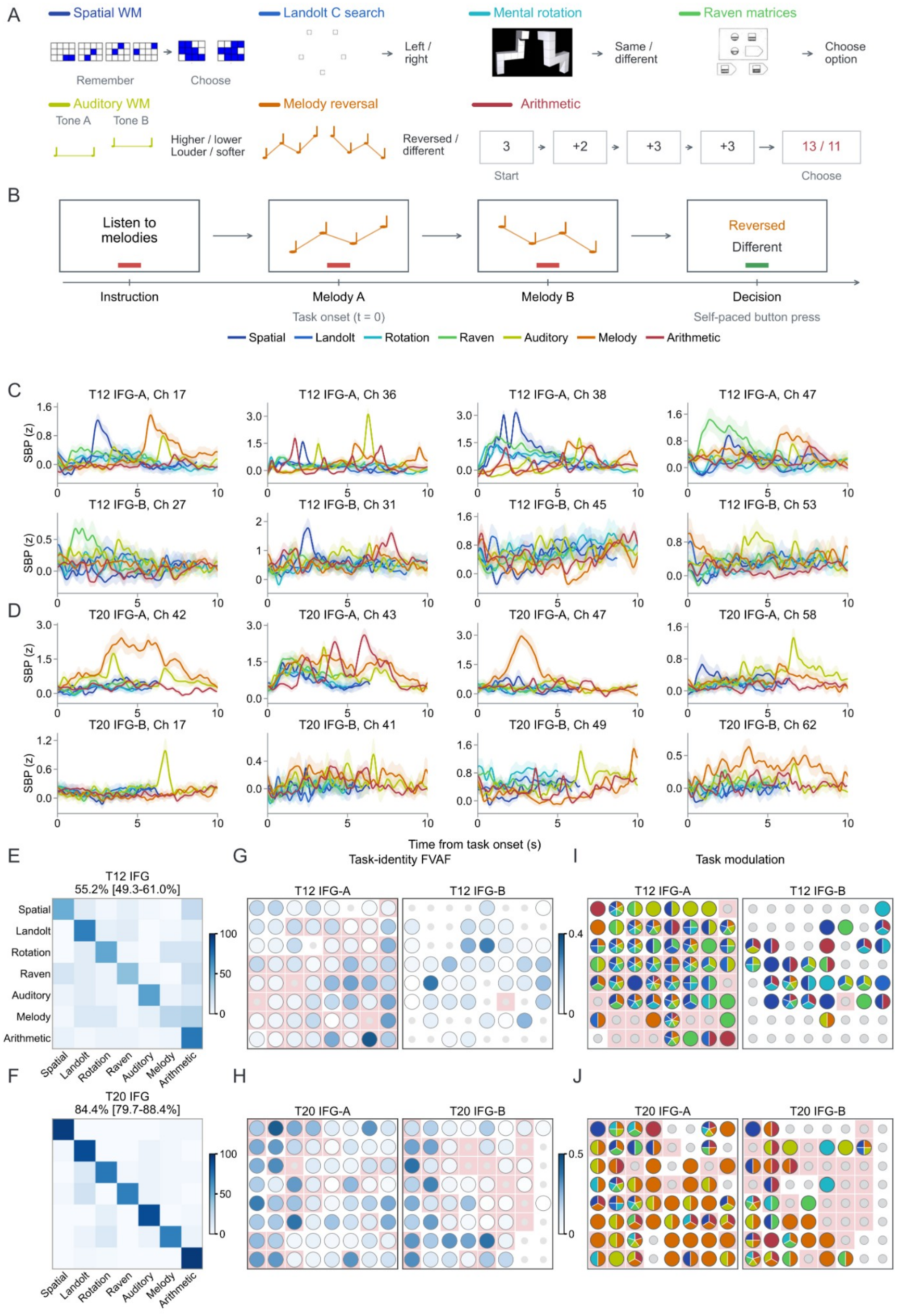
IFG population activity distinguishes diverse cognitive operations beyond language. (A) Seven tasks, intermixed within blocks: spatial working memory, Landolt C visual search, mental rotation, Raven matrices, auditory working memory, melody reversal, and arithmetic. (B) Melody-reversal trial: participants judged whether the second melody reversed the first. (C,D) Example-channel spike-band power in T12 and T20. Lines show task means; shading indicates pointwise 95% Student-t confidence intervals across trials. (E,F) Row-normalized confusion matrices for cross-validated seven-task decoding from T12 and T20 IFG during the 2 s preceding the button push. Chance is 1/7 (14.3%); bracketed accuracies show 95% Clopper–Pearson binomial confidence intervals across held-out trials. (G,H) Task-identity fraction of variance accounted for (FVAF) per channel in T12 and T20. Circles mark significant positive FVAF (one-sided label-shuffle permutation test; uncorrected P < 0.05). (I,J) T12 and T20 channel maps. Colored wedges indicate tasks differing from duration-matched Do Nothing trials (one-way ANOVA; uncorrected P < 0.001); gray circles indicate no significant task. In G–J, light red backgrounds mark greater sentence than nonword responses in an independent language localizer (two-sided t-test; uncorrected P < 0.001).

## Discussion

Broca’s area has been linked to speech and language since Broca’s original report, yet its precise role in these functions still remains unclear, especially given that lesions confined to Broca’s area rarely lead to long-term speech deficits (10–12). Diverse and sometimes conflicting accounts have emphasized potential roles for Broca’s area including articulatory planning (7), the combination of words into syntactic structures (14), and cognitive control (23), further raising the question of how multiple functions might intermix (or not) in Broca’s area (30). We addressed this question by deeply sampling multiunit neural activity across speech, language, and cognitive tasks at the same sites within Broca’s area, creating a rare opportunity to compare neural tuning across these domains at high resolution. Overall, our findings provide evidence that language-responsive sites in Broca’s area support cognitive operations that generate, manipulate and combine words, rather than articulate or plan individual words themselves. These language-responsive sites also differentiated nonlinguistic operations, consistent with broader involvement in cognitive control.

In both participants, Broca’s area carried very little information about phoneme or word identity during either speech planning or attempted production, despite strong representations of both in the premotor cortex (and despite 3 of 4 sites responding positively to a language localizer). These findings argue against the classical conception of Broca’s area as a primary locus of articulatory planning (*3*, *5*, *7*, *21*, *35*), and support converging lesion evidence showing that damage confined to Broca’s area does not cause lasting disruption of speech production (10–12). Prior cooling experiments implicated Broca’s area in speech timing (*36*), while intracranial recordings identified successive lexical, grammatical, and phonological processing effects (*20*). These findings are compatible with operation-sensitive activity that carries relatively little information about individual phoneme or word identity. Importantly, our experiments set a high bar for identifying speech representations: neural activity had to reliably distinguish among one in 39 phonemes or one in 50 words, each presented in isolation. Prior intracranial recording studies reporting speech-related activity in Broca’s area have not assessed item-specific selectivity at this scale, nor have they compared its strength directly with tuning to cognitive operations at the same sites (8, 9). Interestingly, although both participants showed little tuning to isolated words, their tuning to whole sentences differed. In T20, IFG activity robustly distinguished whole sentences and differentiated syntactic structures even across held-out semantic topics. This dissociation between single words and sentences provides new evidence for the selective involvement of Broca’s area in higher-level linguistic functions that emerge when words are combined into structured utterances (14, 15, 18, 19, 37).

The most consistent finding across participants was that activity in Broca’s area strongly represented the linguistic operation used to generate a word, such as solving an analogy or applying a grammatical rule, while carrying little information about the identity of the word itself. This tuning to linguistic operations was both fine-grained and highly structured. Across a broad set of 23 linguistic operations, operations within the same linguistic family elicited more similar activity patterns than operations from different families, yet even closely related operations, such as synonym and antonym generation, could be distinguished. Finally, activity in Broca’s area also differentiated nonlinguistic tasks even at language-responsive sites, suggesting that sensitivity to cognitive operations in Broca’s area extends beyond language. These task-dependent activity patterns resemble the representations of rules, categories, and context described in macaque prefrontal cortex and emphasized in broader accounts of frontal function (*27*, *38–41*). Interestingly, although these language-responsive sites distinguished among nonlinguistic tasks, they did not appear to show the difficulty-related increase in activity previously reported in domain-general subregions of Broca’s area (*30*) (Fig. S1).

Our recordings sampled four sites across two participants with ALS, limiting our ability to determine how responses varied with anatomical location or disease state. Nevertheless, several findings were consistent across participants and recording sites, most notably strong operation tuning coupled with a lack of single-word tuning. The clearest difference was the presence of sentence-level representations in T20 but not T12. T20’s arrays were targeted using a presurgical fMRI language localizer (*29*), which may explain this difference, although one of T12’s arrays responded positively to the language localizer without displaying sentence selectivity. For speech brain–computer interfaces, these results suggest that Broca’s area may not be a promising target for phoneme-level information, but that appropriately targeted sites within Broca’s area could provide useful sentence-level linguistic representations. These sentence-level representations could be combined with phoneme-level representations from the motor cortex, potentially improving speech decoding accuracy.

## Acknowledgments

We thank participants T12 and T20 and their caregivers for their contributions to this research. We thank B. Davis, S. Kosasih, and K. Yu for administrative support. We also thank Laura Gwilliams for her help with manuscript editing and framing discussions.

## Author contributions

Conceptualization: EMK, FRW. Methodology: EMK, FRW, SM, AMV, HC, ADL. Investigation and data collection: EMK, SM, AMV, HC, ADL, FBK, CV, AS, RZW, EW, YZ. Software: EMK, DTA. Formal analysis: EMK. Visualization: EMK, YZ, FRW. Funding acquisition: JMH, SD. Project administration: FRW, JMH, CS. Supervision: FRW, JMH, SD, CS. Writing – original draft: EMK, FRW. Writing – review and editing: EMK, FRW, SD, JMH.

## Data, code, and materials availability

Processed neural and behavioral data, figure source tables, and data dictionaries supporting Figs. 1–4, figs. S1–S5, and fig. S7 will be deposited in Dryad under the Creative Commons CC0 waiver and made publicly available before publication. Analysis and figure-generation code is maintained at https://github.com/nptl-stanford/IFG-final-figures under the MIT License and will be publicly released before publication. Participants consented to data sharing, and the study was approved by Stanford University’s Institutional Review Board (protocol 52060). The release uses participant study codes and excludes direct identifiers, recording dates, absolute timestamps, and linkage keys. Raw voltage recordings, participant imaging, audio, and some stimulus artwork are not included in the release. The CC0 waiver applies to the deposited data and does not grant rights to third-party stimulus artwork.

## AI assistance

OpenAI Codex (models gpt-5.4, gpt-5.5, gpt-5.6-sol, gpt-6-astra, and gpt-6.2-sol) assisted with analysis-code development, figure preparation, and manuscript drafting and editing. Code validation is described in the Materials and Methods. The authors take responsibility for the accuracy and integrity of the analyses and final manuscript.

*List of Supplementary Materials: Materials and Methods; Figs. S1 to S7; Tables S1 to S3*.

## Supplementary Materials for

Neural representations of cognition in Broca’s area

Erin M. Kunz et al.

Corresponding author: Erin M. Kunz

*This file includes:*

Materials and Methods

*Figs. S1 to S7*

Tables S1 *to S3*

## Materials and Methods

### Experimental Design

This study examined neural representations of speech and cognitive operations using intracortical recordings from two participants enrolled in the BrainGate2 clinical trial. Experiments used repeated measurements within each participant, and analyses were performed separately for each participant. Sample size was determined by the availability of participants with implants in the relevant cortical regions; no prospective power calculation was performed. The numbers of recording sessions and trials were determined by task protocols and participant availability, without significance-based stopping. Investigators were not blinded to participant identity or task condition during data collection or analysis. Trial ordering, analyzed sample sizes, and exclusion criteria are described in the corresponding task-specific sections below.

### Study participants

This study includes data from two participants (identified as T12 and T20) who gave informed consent and were enrolled in the BrainGate 2 Neural Interface System clinical trial (ClinicalTrials.gov Identifier: NCT00912041, registered June 3, 2009). This pilot clinical trial was approved under an Investigational Device Exemption (IDE) by the US Food and Drug Administration (Investigational Device Exemption #G090003). Permission was also granted by the Institutional Review Board of Stanford University (protocol #52060; T20 presurgical fMRI, protocol #77597). All research was performed in accordance with relevant guidelines and regulations.

T12 was a left-handed woman with bulbar-onset amyotrophic lateral sclerosis, diagnosed at age 59, whose enrollment and initial implantation were described previously (34). Four 64-channel microelectrode arrays were implanted in the left hemisphere in March 2022: two in ventral premotor cortex (area 6v) and two in pars opercularis (area 44). Areas were estimated using the Human Connectome Project (HCP) multimodal cortical parcellation procedure (42) applied to presurgical neuroimaging data, using MRI sequences described previously (34).

T20 was a left-handed woman with bulbar-onset amyotrophic lateral sclerosis, diagnosed at age 58 and implanted at age 60. Six 64-channel microelectrode arrays were implanted in T20’s left hemisphere in October 2025, with two each in areas 6v, 55b, and 45 (as estimated using the HCP cortical parcellation procedure). Arrays in area 45 and 55b were specifically targeted towards the language network using five runs (30.0 minutes) of the language localizer (29, 43), which contrasts reading sentences vs. reading lists of nonwords. Fig. S1 shows that arrays were placed in clear hotspots of the language localizer contrast (thresholded to retain voxels in the top 10% of t-statistics), and also belong to the individualized estimate of the language-related resting state network #25 from the HCP pipeline.

### Presurgical neuroimaging

T12’s presurgical neuroimaging data have been described previously (34). For T20, structural (T1w, T2w) and functional MRI data were acquired with the sequence parameters listed in table S1 on the 3T GE SIGNA UHP (with a Nova 32-channel coil) at the Stanford Center for Cognitive and Neurobiological Imaging:

**Table S1.**
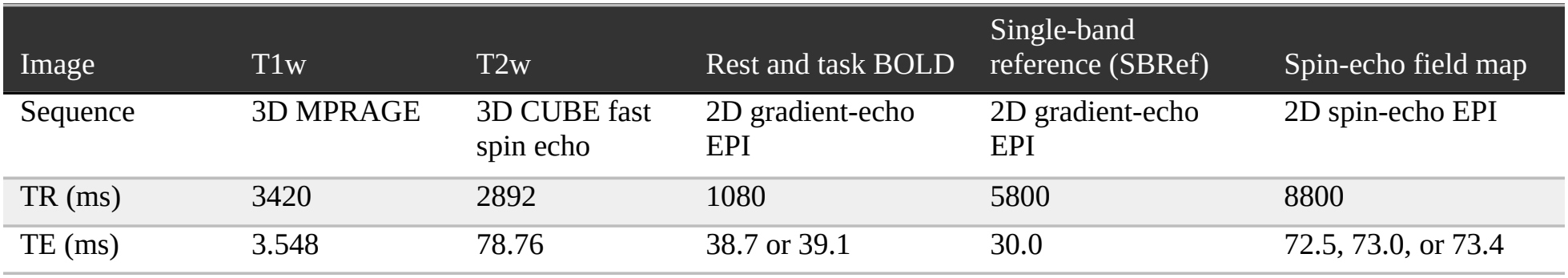
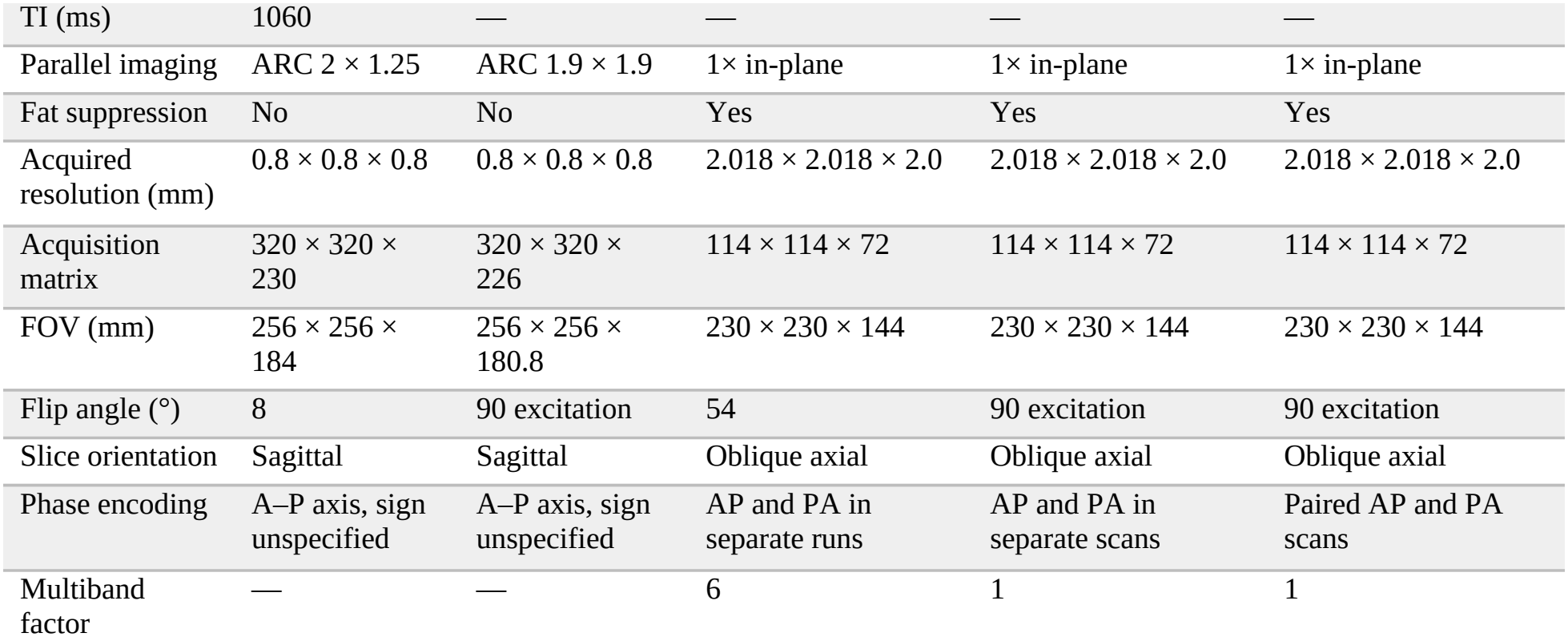
MRI acquisition parameters for participant T20.

For the HCP pipeline (42), 4 runs of resting state data, 5 runs of the reading language localizer (43), 4 runs of the auditory language localizer (44), and 1 run of narrative listening (The Moth, “Where There’s Smoke”) (45) were used to estimate functional connectivity (86.7 minutes total). Spin-echo field map pairs were used for distortion correction, and single-band reference images were used as a target for motion correction and functional-to-anatomical registration. T1-weighted MPRAGE and T2-weighted CUBE images were used to reconstruct the cortical surfaces and estimate relative cortical myelin using the T1w/T2w intensity ratio. We ran the HCP pipelines with QuNex (QuNex Suite 1.2.2, which contains HCP Pipelines build Post-v5.0.0-731e8ba) (46).

We used fMRIprep v24.1.1 (with default settings) to preprocess the imaging data. In our custom HCP-like pipeline, we estimated head motion with FSL MCFLIRT and susceptibility distortion with FSL TOPUP. We aligned the corrected single-band reference to the participant’s T1-weighted image using six-degree-of-freedom boundary-based registration to the pial surface. We combined the motion, distortion, and registration transforms and resampled each BOLD volume once into T1w space. Connectome Workbench mapped the data through the cortical ribbon to the native midthickness surface, where we applied 2 mm full-width-at-half-maximum smoothing.

To estimate the sentences-minus-nonwords language localizer contrast, we analyzed five runs (333 volumes per run at TR = 1.08 s, 30.0 minutes total) using FitLins v0.11.0. We fit a vertexwise fixed-effects general linear model across the five runs. We modeled sentence and nonword blocks with the Glover hemodynamic response function and used run-specific intercepts, cosine drift terms (128 s cutoff), and first-order autoregressive prewhitening within each run. Nuisance regressors included motion and global-signal terms, framewise displacement, five anatomical CompCor components, and indicators for motion outliers and non-steady-state volumes.

MRI data were acquired on a single day across four independent scanning sessions. Table S2 lists the acquisitions in scanner series order within each session.

**Table S2.** MRI acquisitions in scanner series order.

| Session | MRI sequence | Task or acquisition role | PE |
|---|---|---|---|
| Session 1 | 3D MPRAGE | T1-weighted structural image | — |
| Session 1 | 3D CUBE | T2-weighted structural image | — |
| Session 1 | Spin-echo EPI | Distortion field map | PA |
| Session 1 | Spin-echo EPI | Distortion field map | AP |
| Session 1 | Multiband BOLD EPI | Resting state · run 01 | PA |
| Session 1 | Single-band reference EPI | Resting state | AP |
| Session 1 | Multiband BOLD EPI | Resting state · run 02 | AP |
| Session 1 | Spin-echo EPI | Distortion field map | PA |
| Session 1 | Spin-echo EPI | Distortion field map | AP |
| Session 1 | Single-band reference EPI | Resting state | PA |
| Session 1 | Multiband BOLD EPI | Resting state · run 03 | PA |
| Session 2 | Spin-echo EPI | Distortion field map | PA |
| Session 2 | Spin-echo EPI | Distortion field map | AP |
| Session 2 | Single-band reference EPI | Resting state | AP |
| Session 2 | Multiband BOLD EPI | Resting state · run 01 | AP |
| Session 2 | Single-band reference EPI | Reading language localizer | PA |
| Session 2 | Multiband BOLD EPI | Reading language localizer · run 01 | PA |
| Session 2 | Single-band reference EPI | Reading language localizer | AP |
| Session 2 | Multiband BOLD EPI | Reading language localizer · run 02 | AP |
| Session 2 | Single-band reference EPI | Reading language localizer | PA |
| Session 2 | Multiband BOLD EPI | Reading language localizer · run 03 | PA |
| Session 2 | Single-band reference EPI | Reading language localizer | AP |
| Session 2 | Multiband BOLD EPI | Reading language localizer · run 04 | AP |
| Session 2 | Single-band reference EPI | Reading language localizer | PA |
| Session 2 | Multiband BOLD EPI | Reading language localizer · run 05 | PA |
| Session 3 | Spin-echo EPI | Distortion field map | PA |
| Session 3 | Spin-echo EPI | Distortion field map | AP |
| Session 3 | Single-band reference EPI | Auditory language localizer | PA |
| Session 3 | Multiband BOLD EPI | Auditory language localizer · run 01 | PA |
| Session 3 | Single-band reference EPI | Auditory language localizer | AP |
| Session 3 | Multiband BOLD EPI | Auditory language localizer · run 02 | AP |
| Session 4 | Spin-echo EPI | Distortion field map | PA |
| Session 4 | Spin-echo EPI | Distortion field map | AP |
| Session 4 | Single-band reference EPI | Auditory language localizer | PA |
| Session 4 | Multiband BOLD EPI | Auditory language localizer · run 01 | PA |
| Session 4 | Single-band reference EPI | Auditory language localizer | AP |
| Session 4 | Multiband BOLD EPI | Auditory language localizer · run 02 | AP |
| Session 4 | Single-band reference EPI | The Moth · Where There’s Smoke | PA |
| Session 4 | Multiband BOLD EPI | The Moth · Where There’s Smoke · run 01 | PA |

### Neural recording

Voltage time series signals were recorded using the Neuroplex-E system (Blackrock Microsystems) and transmitted via a cable attached to a percutaneous connector. Signals were analog filtered (4th order Butterworth with corners at 0.3 Hz to 7.5 kHz), digitized at 30 kHz (250 nV resolution) and fed into custom software for digital filtering and feature extraction. This software was implemented using either Simulink Real-Time (T12 early sessions) or the Backend for Realtime Asynchronous Neural Decoding (BRAND; T12 later sessions and T20) (47). Digital signal processing and feature extraction were performed on a dedicated computer, while an additional Windows computer controlled task starting and stopping and interfaced with the Neuroplex-E system.

The Simulink system used a 250-Hz fourth-order Butterworth high-pass filter followed by a 112-tap reverse FIR filter, which implements noncausal filtering with an approximately 4-ms filtering delay (48). BRAND used Butterworth bandpass filtering with design order N=4 and edges of 250–5000 Hz, applied forward and backward to padded segments comprising the current and preceding 1-ms packets. Both pipelines incorporated linear-regression referencing. Task software was implemented using the Psychophysics Toolbox in MATLAB (Simulink sessions) or Python (BRAND sessions).

All electrophysiological analyses used spike-band power (SBP) as a measure of local neural spiking activity (49). In the Simulink-based system, SBP was the sum of squared filtered voltages within a bin. In BRAND, SBP was computed as mean squared voltage within each 1-ms interval, clipped to limit extreme values, and averaged over 20 ms. The analyzed early T12 phoneme and word sessions used an offline NS5-derived path: downsampling to 15 kHz, nominal 250–4900-Hz forward/backward filtering, linear-regression referencing, and mean-square power in 20-ms bins.

### Neural preprocessing

Before smoothing or trial-window averaging, SBP was normalized independently within each continuous acquisition block and electrode using a robust z-scoring procedure. First, we subtracted the median across the complete block and divided by 1.4826 times the median absolute deviation from that median. Samples with an absolute normalized value greater than 10 were then set to zero.

Temporal smoothing, where applied, used a Gaussian kernel. The kernel standard deviation was 100 ms. Sentence-structure/topic, MOLT windowed decoding, and expanded language-operation decoding used unsmoothed window averages. Nonlinguistic task-onset traces were smoothed within each recording block; pre-response features and duration-matched contrasts were smoothed separately within recording blocks.

Block normalization and temporal smoothing preceded the division of trials into training and test sets. No second electrode-standard-deviation scaling was applied. Additional mean subtraction is specified for the relevant analyses below.

### Neural decoding using naïve Bayes classifiers

Speech, sentence, language-operation, and nonlinguistic-task decoding used Gaussian naïve Bayes classifiers with equal class priors and a shared diagonal within-class covariance matrix, equivalent to diagonal linear discriminant analysis. Each trial was represented by one mean SBP value per included electrode in the analysis window. Within each training fold, we estimated each class’s mean response and pooled each electrode’s within-class sum of squared deviations across classes, dividing by the total within-class degrees of freedom. The resulting electrode-specific variances were shared across classes and bounded below at 10⁻⁸. Held-out trials were assigned to the class with the largest Gaussian log-likelihood. Unless otherwise specified, trials were shuffled within class and divided into up to ten stratified folds, limited by the smallest class, with each trial predicted once by a model trained on the remaining folds.

Accuracy was the fraction of correctly classified held-out trials; confusion matrices were normalized within each true class. Chance accuracy was 1/K for K classes. Exact 95% binomial confidence intervals were calculated across held-out trials using the Clopper–Pearson method (50).

### Overview of data collection sessions

Neural data were recorded in 2-6 hour “sessions” on scheduled days, which typically occurred 2-3 times per week. During the sessions, participants sat in either a wheelchair or power lift chair in an upright position, with a pillow placed to support her head and neck, and her hands resting on her lap. A computer monitor placed in front of the participant displayed task cues. Data were collected in a series of 5-10 minute “blocks” consisting of an uninterrupted series of trials. In between these blocks, participants were encouraged to rest as needed.

Table S3 lists all 17 recording sessions contributing to the main and supplementary analyses. The experiments assessed attempted production of phonemes, words and sentences (Fig. 1; figs. S1–S3), a factorial cross of 6 linguistic operations and 6 spoken responses (Fig. 2; figs. S4,S5), a broader set of 23 linguistic operations (Fig. 3; figs. S6,S7), and nonlinguistic cognitive tasks (Fig. 4).

**Table S3.** Recording sessions contributing to the main and supplementary analyses.

| Participant | Post-implant day | Task | Data analyzed | Task software |
|---|---|---|---|---|
| T12 | 27 | Phoneme production | 780 active trials (39 phonemes) | Simulink |
| T12 | 34 | Word production | 1,000 active trials (50 words) | Simulink |
| T12 | 365 | Sentence production | 780 active trials (39 sentences) | Simulink |
| T12 | 625 | Language localizer | 192 active trials (96 sentences, 96 nonwords) | Simulink |
| T12 | 967 | Spatial working memory localizer | 48 active trials (24 easy, 24 hard) | Simulink |
| T12 | 1121 | MOLT | 628 active trials and 22 Do Nothing trials | Simulink |
| T12 | 1315 | Expanded language operations | 550 active trials and 24 Do Nothing trials | BRAND |
| T12 | 1394 | Nonlanguage battery | 288 active trials and 18 Do Nothing trials | BRAND |
| T12 | 1443 | Sentence structure and topic | 341 of 360 active trials retained (36 sentences) | BRAND |
| T20 | 34 | MOLT | 660 active trials and 60 Do Nothing trials | BRAND |
| T20 | 36 | Expanded language operations | 506 active trials and 22 Do Nothing trials | BRAND |
| T20 | 50 | Word production | 1,000 active trials (50 words) | BRAND |
| T20 | 66 | Sentence production | 800 active trials (40 sentences) | BRAND |
| T20 | 71 | Phoneme production | 780 active trials (39 phonemes) | BRAND |
| T20 | 101 | Language localizer | 400 active trials (200 sentences, 200 nonwords) | BRAND |
| T20 | 106 | Nonlanguage battery and spatial localizer | 288 active trials and 18 Do Nothing trials. The 288 active trials included 36 spatial localizer trials (18 easy, 18 hard). | BRAND |
| T20 | 150 | Sentence structure and topic | 466 active trials retained (36 sentences) | BRAND |

*Speech production and sentence-level representations (Figures 1, S1-3*)

### Instructed delay speech tasks

To compare representations of speech preparation and attempted production, participants performed separate phoneme, word, and sentence production tasks (Fig. 1). A phoneme, word or sentence cue was presented visually as text during an instructed delay period, after which a go cue instructed the participant to attempt to produce the cued response. Interleaved “Do Nothing” trials provided a control condition without an attempted spoken response. The phoneme task included 39 conditions, and the word task included 50 conditions, each repeated 20 times. The sentence task included 39 conditions for T12 and 40 for T20, also repeated 20 times. All trials were randomly interleaved across balanced experimental blocks. Due to their ALS, T12 and T20 could no longer speak intelligibly; they were instructed to speak to the best of their ability. For the sentence production tasks, participants attempted to speak the sentence at their own rate and then pressed a button to indicate completion and to advance to the next trial.

### Speech identity decoding

For speech identity decoding (Fig. 1D,E), we averaged each electrode’s SBP over the complete delay or go period of each trial to generate 128 × 1 feature vectors, using both 64-electrode arrays in each region. Separate classifiers were fit for each task, epoch, participant, and cortical region (Broca’s area or premotor cortex).

### Single channel speech modulation and selectivity

Electrode-level modulation compared active and Do Nothing trials (fig. S2A,B). Phoneme and word modulation used complete delay and go epochs. Sentence delay modulation for both participants used the entire delay epoch. T12 sentence go modulation (production) used the first 3 s after the go cue, while T20 sentence go modulation used the complete go epoch. Speech-versus-Do Nothing modulation was assessed using two-sided, equal-variance t tests at an uncorrected threshold of P < 0.001.

We quantified condition selectivity for each channel using the cross-validated fraction of variance accounted for by condition (FVAF, Fig. 1F,G and fig. S2C). After robust normalization, we averaged each channel’s response over the relevant time window on each trial. We randomly assigned trials to 10 equal-sized test sets, reserving any leftover trials for training only. For each fold, we predicted the response on each held-out trial using the mean response of training trials from the same condition.

*For each channel,*

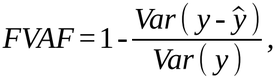

where *y* and *ŷ* denote the observed and predicted responses, respectively. We calculated *P* values using 200 random permutations of the condition labels and applied the plus-one correction.

### Sentence structure and semantic topic task

To assess the representation of sentence structure and topic, we used 36 sentences crossing six structures with six semantic topics (Fig. 1 and fig. S3). The structures were active declarative, passive, conditional, relative-clause, contrast, and question; the topics were farming, war, medicine, space, education, and ocean. Participants read the cued sentence during the delay and attempted to produce it after the go cue.

### Sentence identity and cross factor decoding

Sentence identity, structure, and topic were decoded from SBP averaged over each trial’s entire delay or go period, using all 128 IFG electrodes (Fig. 1H,I). Trials with premature button responses, defined as go durations below the median minus three robust standard deviations (robust SD = 1.4826 × MAD), were excluded, leaving 341 of 360 trials for T12 and 466 of 468 for T20. The same trials were used for both epochs.

Sentence-identity decoding used class-stratified cross-validation with eight folds for T12 and ten for T20, assigned round-robin within each class in recorded trial order. Structure decoding trained on five topics and tested on the sixth; topic decoding trained on five structures and tested on the sixth. Rotating through all six held-out categories yielded one prediction per trial, with all repetitions of each test sentence excluded from training.

### Localizer tasks

We used two electrophysiological localizers to measure channel responses to language and spatial working memory load (fig. S1). In the reading localizer, participants read sentences or lists of pronounceable nonwords. This contrast targets regions involved in retrieving word meanings and combining them into phrases and sentences (43). In the spatial working memory localizer, participants remembered locations on a grid and chose which of two patterns matched the locations they had seen. Hard trials required participants to remember more locations than easy trials, a manipulation used to identify regions of the multiple-demand network that respond more strongly as task demands increase (51, 52). Language responses were averaged over a 5.4-s window spanning the serial presentation of 12 words or nonwords. Spatial-working-memory responses were averaged across grid presentation and the first second of the choice period. For each channel, we calculated the mean response difference as sentences minus nonwords for reading and easy minus hard for spatial working memory. We assessed each contrast with a two-sided, equal-variance *t* test at an uncorrected threshold of *P* < 0.001.

### Multi operation language task

#### Task design

The multi-operation language task (MOLT) was designed to compare linguistic operations while sampling the same intended responses across operations (Fig. 2). Six operations were tested: semantic association, rhyme generation, grammatical transformation, reverse Pig Latin transformation, repetition, and picture naming. The intended responses were Boat, Cat, Drive, Fly, Knife, and Run for T12, and Spoon, Car, Dog, Jump, Swim, and Learn for T20. Every trial of each word/operation combination had unique prompts, and there were 15–22 trials per combination. All word/operation combinations were randomly intermixed within experimental blocks.

In the MOLT task, two successive cues presented an example input and its corresponding output, followed by a target to which the participant applied the same operation. For example, in the analogy condition, FISH followed by SWIM establishes the relationship, and BIRD cues the response FLY. The target presentation also served as the go cue for attempted production (participants were instructed to attempt to say the answer aloud as soon as they thought of it and then push a button to signify they had completed the trial). The analyzed datasets contained 628 active and 22 Do Nothing trials for T12, and 660 active and 60 Do Nothing trials for T20.

### Time resolved word and operation decoding

Answer identity and operation identity were decoded separately using 500-ms windows advanced in 100-ms steps (Fig. 2E,F; fig. S4A,B). Each point on the decoder accuracy line corresponds to a window ending at that time. Confusion matrices were evaluated at the maximum cross-validated accuracy for each factor and region (Fig. 2G,H; fig. S4C,D).

### Population modulation and response times

Population-modulation traces used the same 500-ms window duration and 100-ms step, plotted at window centers (fig. S4E–H). For each operation-by-answer condition, we averaged across channels and trials and subtracted the shared Do Nothing mean.

Response intervals were measured from go to the recorded end of the response period (button press) and summarized by operation (fig. S5A).

### Word and operation selectivity

Word and operation selectivity were quantified using cross-validated FVAF during the complete Go epoch (Fig. 2I,J), following the procedure described above under “Single channel speech modulation and selectivity”, with 200 label permutations.

### Held out population trajectories

We used one set of trials to estimate the principal components (PCs) of population activity and a separate set to plot how activity along each PC evolved over time (fig. S5B). We randomly divided active trials into balanced training and test sets. Each set contained 28 trials per operation for T12 and 30 for T20.

We used only training trials to select channels. We retained channels whose responses differed between at least one operation and the Do Nothing condition during the first second after the go cue (ANOVA, P < 10⁻⁵). This yielded 35 channels for T12 and 56 for T20. We analyzed smoothed, block-normalized SBP from 0 to 6.5 s after the first cue. For each retained channel, we subtracted its training-set mean from both sets.

Within each set, we averaged trials by operation to obtain a time course for each channel and operation. At each time point, we then subtracted each channel’s mean across the six operations. This expressed the response to each operation relative to the average response at that time. We scaled the centered responses by dividing by the square root of the number of retained channels. Using singular value decomposition, we fit PCA to the resulting training-set responses across operations and time points.

We used the PC loadings from the training set to calculate scores for the held-out responses. For operation *o*, the plotted score on PC *k* at time *t* was

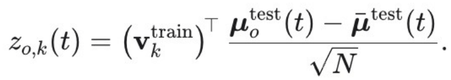

Here, vₖ is the loading vector for PC *k* estimated from the training trials. The vector μₒ(t) contains the mean held-out response of each channel for operation *o* at time *t*, and μ̄(t) is the average of these vectors across all six operations. *N* is the number of retained channels.

### Expanded language operation task

#### Task design

The expanded language-operation task sampled 23 operations grouped into phonology, morphology, grammar, syntax, image-based operations, semantics, and generation (Fig. 3 and fig. S6). Phonological and morphological conditions required adding, deleting, or replacing a phoneme or morpheme. Other conditions included noun/verb analogies and completion, sentence transformations, image interpretation, semantic relationships, and word generation. Responses were self-paced, except that generation and Do Nothing Go periods had fixed durations of 12 s and 3.5 s, respectively. The aligned datasets contained 550 active and 24 Do Nothing trials for T12, and 506 active and 22 Do Nothing trials for T20.

### Features and decoding

For expanded language-operation decoding and similarity analyses, we averaged SBP from 0.5 to 1.5 s after the go cue (51 samples at 20-ms spacing) to yield N × 1 IFG activity vectors for each participant, where N is the number of selected channels.

For expanded language-operation decoding, channels were selected by comparing all active trials with Do Nothing using a two-sided equal-variance t test at P < 0.05, retaining 93 T12 and 78 T20 IFG channels.

The same selected channels were used for the 23-operation decoder (Fig. 3A,B) and separate decoders within each family (Fig. 3C,D), using ten stratified trial folds. Accuracy intervals were 95% Clopper– Pearson binomial confidence intervals across held-out trials.

### Within family channel selectivity

Separate one-way ANOVAs tested neural tuning to operation identity within each of the seven families, using the same 0.5–1.5 s post-go SBP window (fig. S7). The Figure 3 channel-selection mask was not applied to these tests. Channel maps used P < 0.001, uncorrected for multiple comparisons.

### Population similarity and hierarchical clustering

For estimating representational similarity, mean activity vectors for each condition were computed using the same selected channels and SBP window as the decoders (Fig. 3E,F). We subtracted each channel’s mean across the 23 operations and compared the centered population vectors using Pearson correlation. Hierarchical clustering used average linkage and optimal leaf ordering, with Euclidean distances between rows of the correlation matrix. Within– and between-family summaries averaged the 28 and 225 unique off-diagonal pairs, respectively.

### Nonlinguistic cognitive task battery

#### Task design

To compare activity in Broca’s area across cognitive domains, participants performed a battery comprising spatial working memory, visual search, mental rotation, matrix reasoning, auditory working memory, melody reversal, and arithmetic (Fig. 4). Spatial-working-memory trials required remembering a spatial pattern and selecting the matching probe. Visual-search trials required identifying the orientation (left or right) of a target Landolt C (53). Mental-rotation trials required judging whether two shapes were the same under rotation, and matrix-reasoning trials required selecting the missing item in a Raven matrix between two choices. Auditory-working-memory trials required comparing tones along a cued dimension, pitch or loudness. Melody trials required assessing whether a second sequence reversed the first.

Arithmetic trials required maintaining and updating a numerical result through successive additions or subtractions. All tasks resulted in a binary decision between two response options and participants pushed one of two buttons accordingly.

Each task included easy and hard conditions. Each participant contributed nine analyzed blocks containing 288 active trials: 72 for arithmetic and 36 for each other task.

### Response alignment

Nonlinguistic task responses were aligned to the recorded task-presentation event for time-course analyses. Task decoding used mean SBP during the 2 s preceding the button push.

### Array responses and channel selectivity

To compute channel selectivity maps (Fig. 4I,J), window-averaged neural responses to each task were compared with Do Nothing using two-group ANOVAs. The neural window extended from task onset to the participant’s mean response time for that task, with the same window applied to the control trials.

### Task decoding

Task-identity FVAF (Fig. 4G,H) was calculated from 100-ms-smoothed SBP averaged over the 2 s preceding the button push, using the same 10-fold class-mean prediction procedure and 200 label permutations described above for speech selectivity.

To decode amongst operations in the nonlinguistic task battery, we used the Gaussian naïve Bayes classifier described above on the unsmoothed two-second pre-response SBP features (Fig. 4E,F). Five-fold stratified cross-validation yielded one held-out prediction per trial.

### AI-assisted code development

OpenAI Codex (models gpt-5.4, gpt-5.5, gpt-5.6-sol, gpt-6-astra, and gpt-6.2-sol) was used to assist with writing, revising, and debugging analysis and plotting code. The electrophysiological analysis code prepared for release was rerun using the packaged processed inputs, and numerical outputs were compared with the corresponding saved analysis results and figure source tables.

### Supplementary Figures

**Figure S1.**
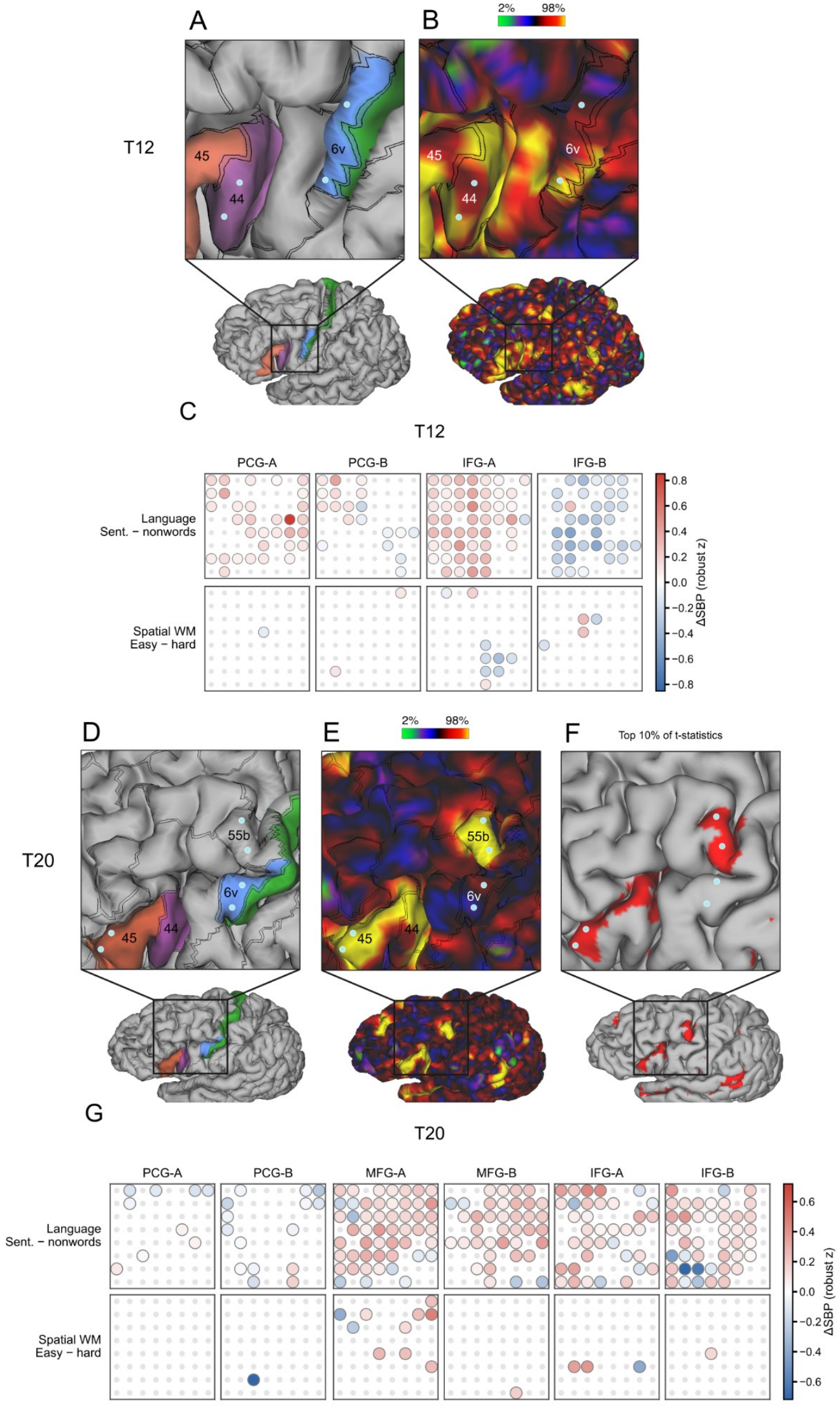
Array placement and localization within functional networks. (A) Approximate array locations on participant T12’s inflated brain, rendered with Connectome Workbench and overlaid on HCP cortical areal boundaries. (B) HCP language-network component shown on T12’s individual cortical surface. (C) T12 single-channel network-localizer maps including PCG, IFG arrays. The top row shows the language-localizer contrast, sentences minus nonwords; the bottom row shows the spatial working-memory contrast, easy minus hard. Values are differences in robust-z-scored spike-band power. Large circles indicate channels significant by per-channel two-sample testing; faint dots mark electrode positions. Red denotes language-network–positive effects and blue denotes multiple-demand/spatial-WM–positive effects. Each column is one microelectrode array. (D) Same as A for participant T20. (E) Same as B for participant T20. (F) T20 individual fMRI language localizer, sentences greater than nonwords, thresholded to retain the top 10% of t-statistics and shown on T20’s cortical surface with array locations overlaid. (G) Same as C for participant T20, including PCG, MFG, and IFG arrays.

**Figure S2:**
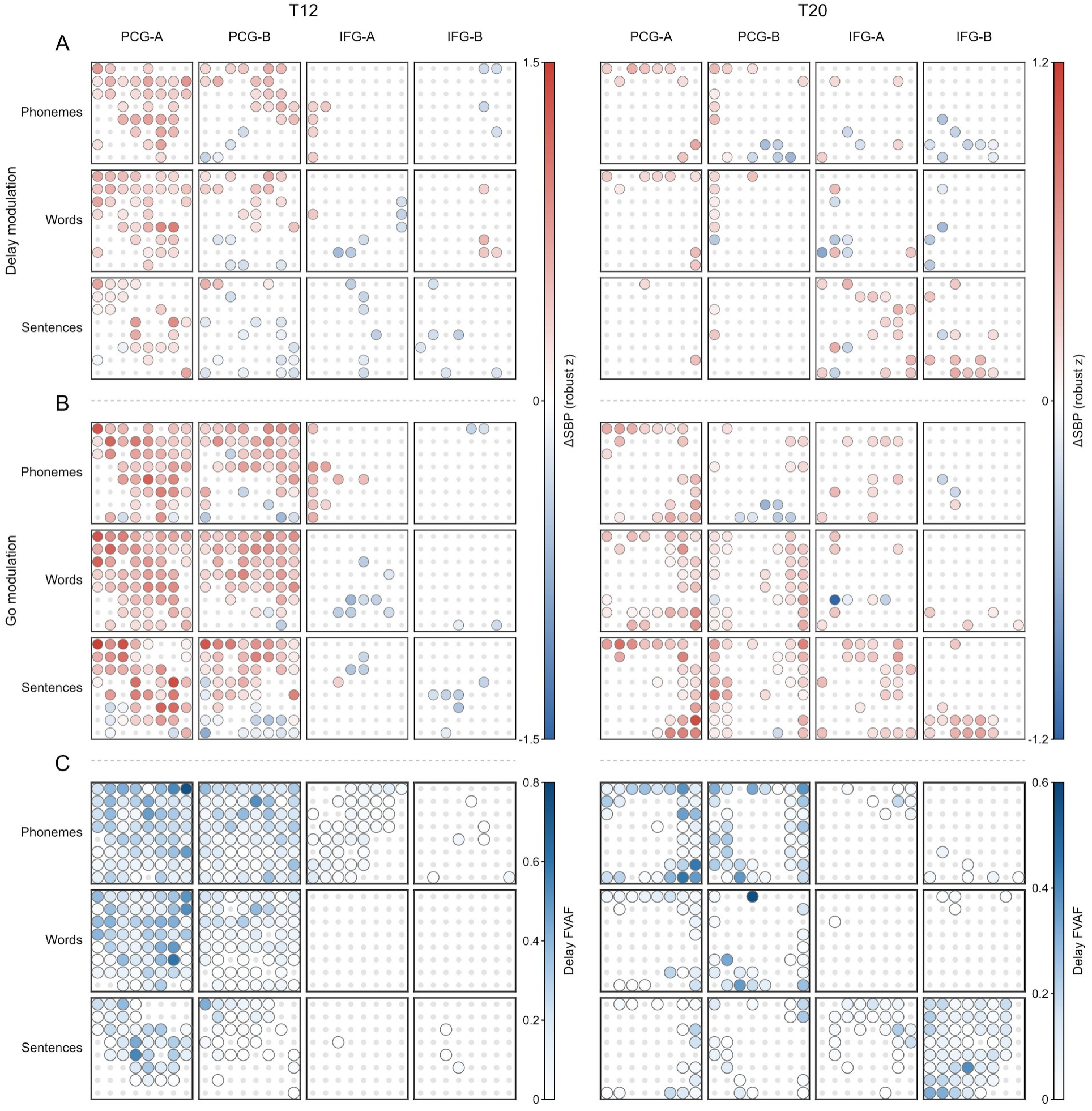
Instructed speech modulation and selectivity across arrays. (A) Delay-period spike-band-power modulation for phoneme, word, and sentence tasks in participants T12 and T20. Each circle is one channel; columns are individual microelectrode arrays. Values show whole-window all-condition activity minus rest in robust z-scored spike band power. Circles are drawn only for channels with significant spoken versus do-nothing modulation by per-channel two-sample testing (P < 0.001). Red indicates increased activity relative to rest and blue indicates decreased activity. (B) Same as A for the “Go” epoch. (C) Delay-period fraction of variance accounted for (FVAF) for phoneme, word, and sentence identity, computed using 10-fold cross-validated class-mean prediction. Circles indicate channels significant by a one-sided label-shuffle FVAF permutation test (P < 0.05) with FVAF > 0.

**Figure S3.**
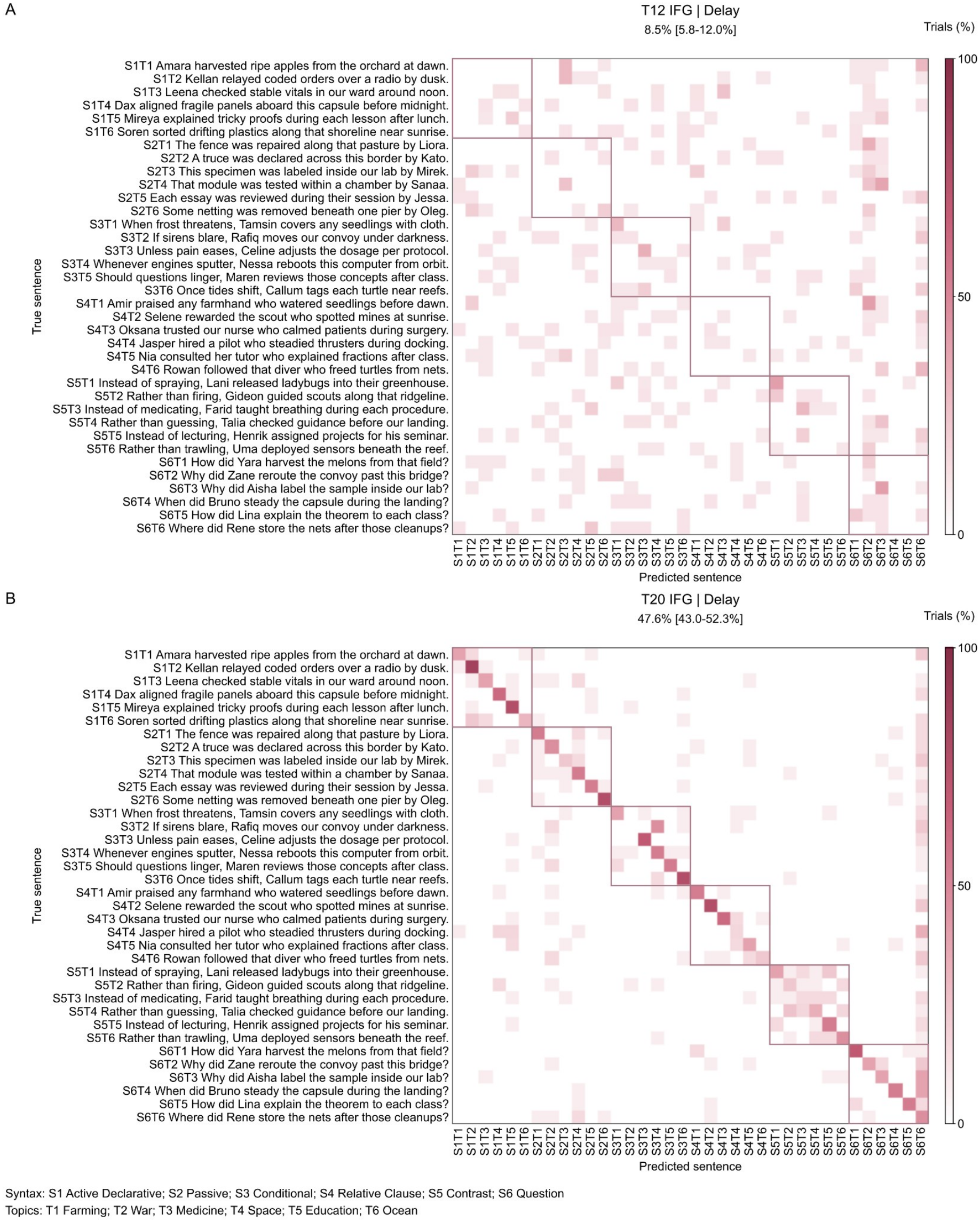
Sentence identity decoding in IFG during the syntax–topic task. (A, B) Full sentence-identity confusion matrices during delay for T12 IFG (A) and T20 IFG (B), using robust-z-scored spike-band power. S and T denote syntactic structure and topic, respectively; rose outlines identify the six diagonal syntax groups. Chance is 1/36. Values above each matrix give accuracy [95% Clopper–Pearson binomial confidence interval across held-out trials].

**Figure S4:**
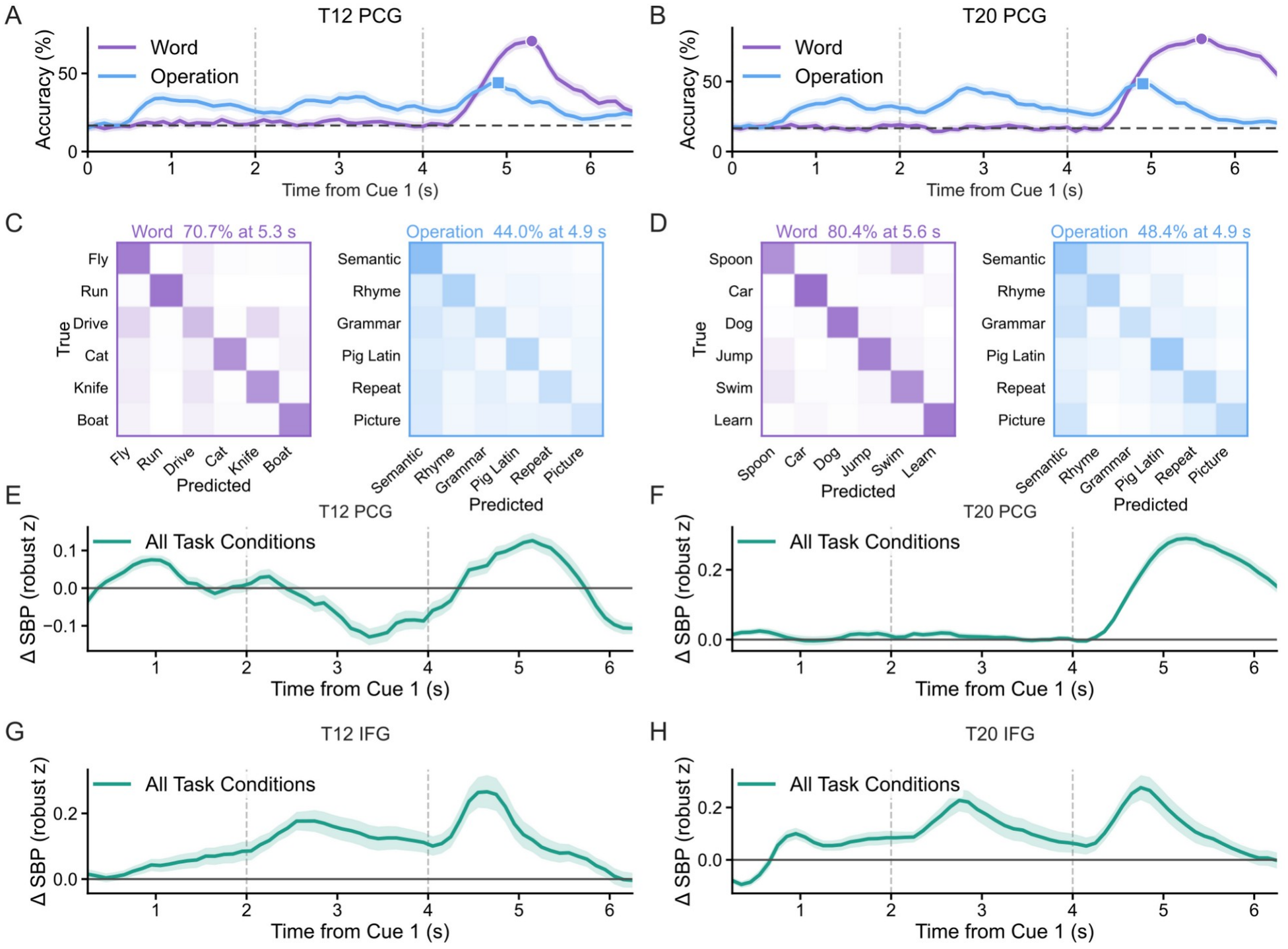
IFG and PCG preferentially represent operations and spoken words, respectively. (A,B) Cross-validated word and operation decoding from PCG activity in T12 (A) and T20 (B). Decoding used 500-ms windows stepped every 100 ms. Shading indicates exact 95% binomial confidence intervals across pooled held-out predictions, and the horizontal dashed line indicates chance (16.7%). (C,D) Row-normalized confusion matrices at the peak decoding windows. (E,F) Mean PCG SBP modulation across conditions relative to the rest condition. (G,H) Mean IFG SBP modulation across conditions relative to the rest condition. Lines show equally weighted means across all condition means; shading indicates pointwise 95% Student-t confidence intervals across those condition means.

**Figure S5.**
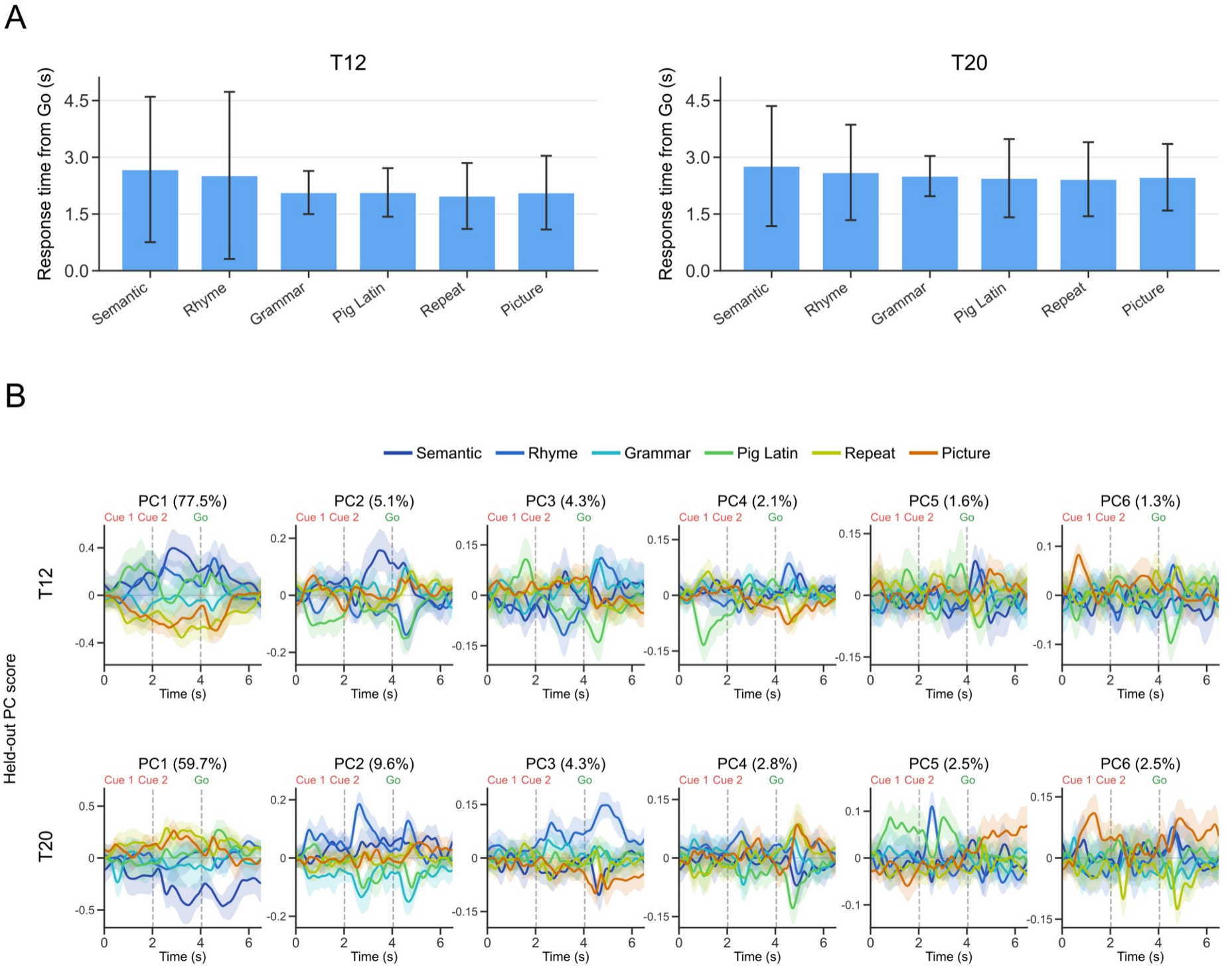
Response durations and held-out operation-specific IFG dynamics. (A) Response time from the Go cue for each operation. Bars show means and error bars denote one standard deviation across trials. (B) Split-half cross-validated PCA trajectories for the six operations in T12 IFG and T20 IFG. Channels were selected and PCA loadings were estimated using training trials and applied to held-out trials. Lines show held-out trial means, shading denotes pointwise 95% Student-t confidence intervals across held-out trials, and percentages indicate training variance explained.

**Figure S6.**
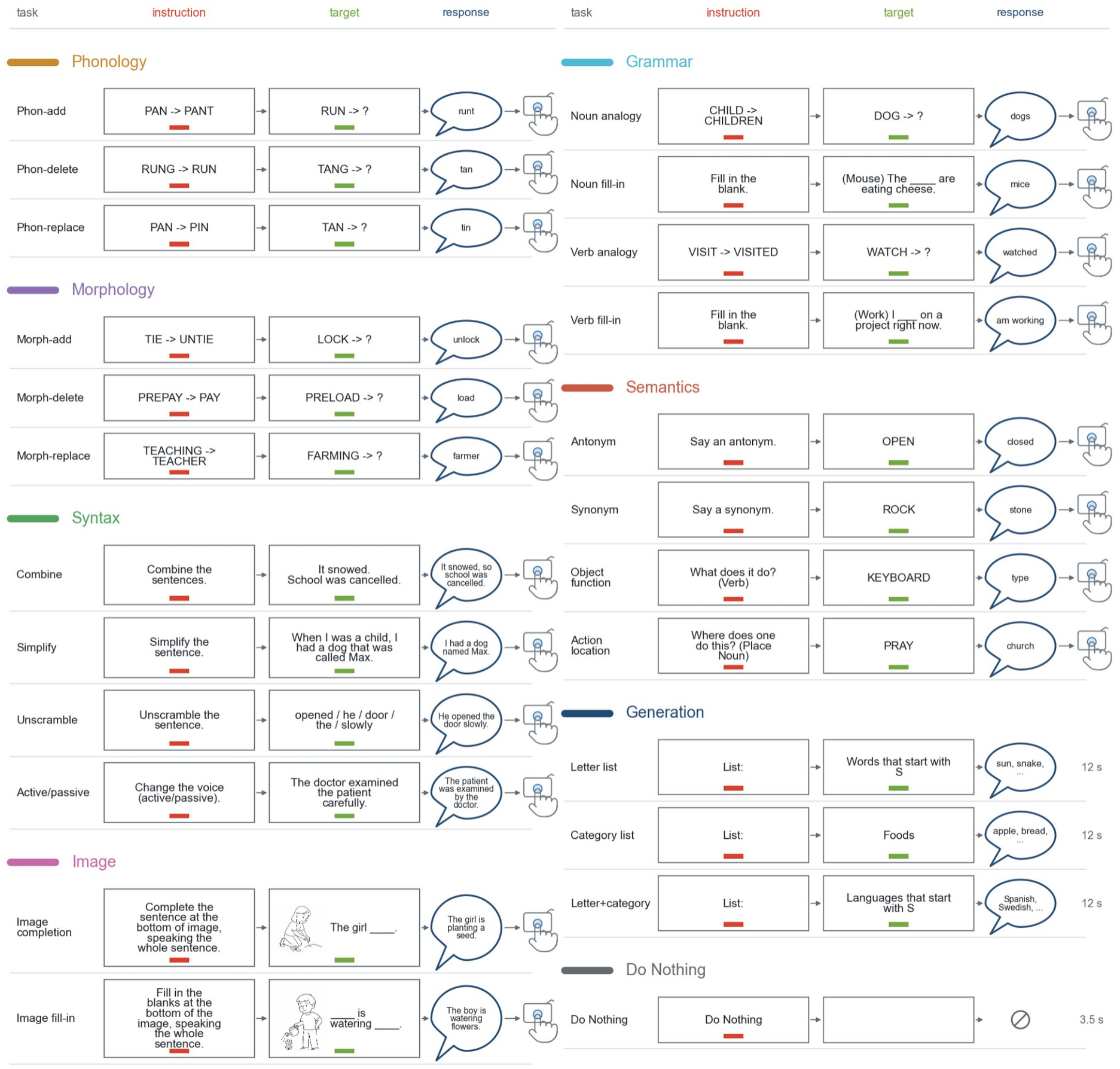
Structure of the linguistic operations task. Participants performed up to 24 unique trials for each of 23 operations spanning seven predefined categories: phonology, morphology, grammar, syntax, image-captioning, semantics, and word generation. Each row illustrates the progression from an instruction screen to a target stimulus and spoken response. Participants pressed a button after completing self-paced responses. Word-generation trials used a fixed 12-s response interval, during which participants spoke as many words as possible that matched the specified criteria.

**Figure S7.**
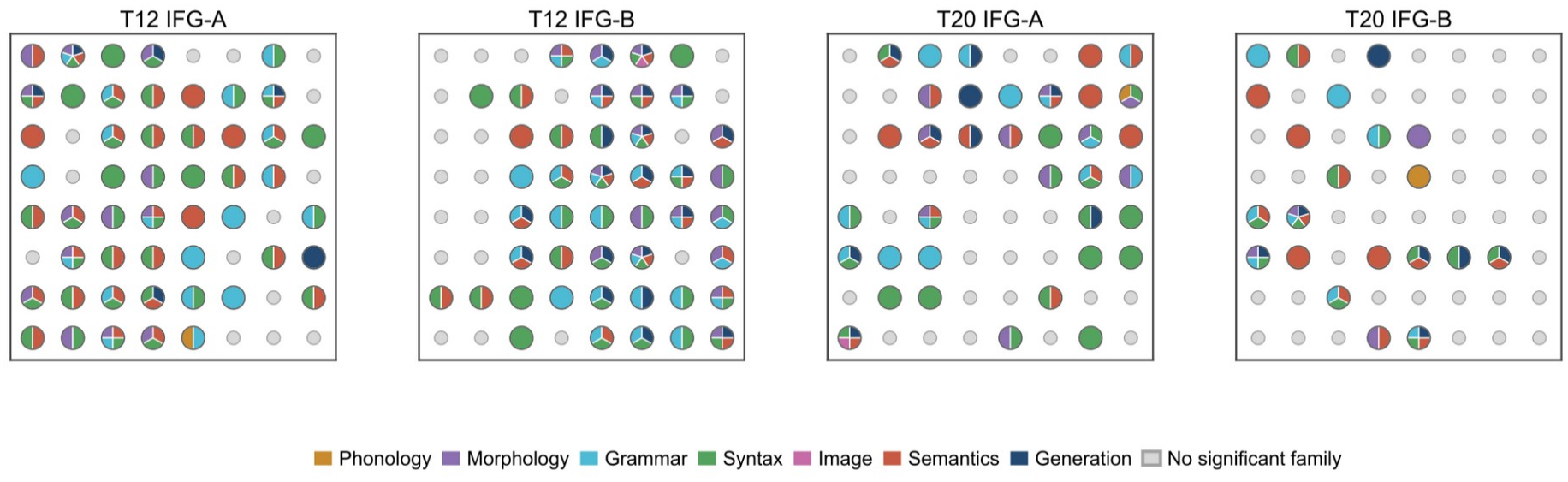
Spatial distribution of linguistic operation representations across arrays. Each circle represents one channel within the 8 × 8 arrays in T12 IFG and T20 IFG. For each channel and linguistic family, a one-way ANOVA compared mean activity across the operations within that family. Colors indicate operation families in which activity differed significantly across operations at an uncorrected threshold of P < 0.001. Gray circles indicate channels that were not significant for any family.

## References and Notes

1. P. Tremblay, A. S. Dick, Broca and Wernicke are dead, or moving past the classic model of language neurobiology. Brain Lang. 162, 60–71 (2016).

2. P. Broca, Remarks on the seat of the faculty of articulated language, following an observation of aphemia (loss of speech). Bulletin de la Société Anatomique 6, 330–357 (1861).

3. P. Indefrey, W. J. M. Levelt, The spatial and temporal signatures of word production components. Cognition 92, 101–144 (2004).

4. J.-F. Démonet, G. Thierry, D. Cardebat, Renewal of the neurophysiology of language: functional neuroimaging. Physiol. Rev. 85, 49–95 (2005).

5. P. Indefrey, The spatial and temporal signatures of word production components: a critical update. Front. Psychol. 2, 255 (2011).

6. B. Rapp, A. Buchwald, M. Goldrick, Integrating accounts of speech production: the devil is in the representational details. Lang. Cogn. Neurosci. 29, 24–27 (2014).

7. G. Hickok, Computational neuroanatomy of speech production. Nat. Rev. Neurosci. 13, 135–145 (2012).

8. E. M. Mugler, M. C. Tate, K. Livescu, J. W. Templer, M. A. Goldrick, M. W. Slutzky, Differential representation of articulatory gestures and phonemes in precentral and inferior frontal gyri. J. Neurosci. 38, 9803–9813 (2018).

9. S. Duraivel, S. Rahimpour, K. Barth, C.-H. Chiang, C. Wang, S. C. Harward, S. P. Lad, D. P. Sexton, A. H. Friedman, S. R. Sinha, G. Hickok, D. G. Southwell, J. Viventi, G. Cogan, Distinct neural processes link speech planning and execution. *Nat*. Hum. Behav. 10, 2246–2261 (2026).

10. J. P. Andrews, N. Cahn, B. A. Speidel, J. E. Chung, D. F. Levy, S. M. Wilson, M. S. Berger, E. F. Chang, Dissociation of Broca’s area from Broca’s aphasia in patients undergoing neurosurgical resections. J. Neurosurg. 138, 847–857 (2023).

11. A. Gajardo-Vidal, D. L. Lorca-Puls, PLORAS team, H. Warner, B. Pshdary, J. T. Crinion, A. P. Leff, T. M. H. Hope, S. Geva, M. L. Seghier, D. W. Green, H. Bowman, C. J. Price, Damage to Broca’s area does not contribute to long-term speech production outcome after stroke. Brain 144, 817–832 (2021).

12. J. P. Mohr, M. S. Pessin, S. Finkelstein, H. H. Funkenstein, G. W. Duncan, K. R. Davis, Broca aphasia: pathologic and clinical. Neurology 28, 311–324 (1978).

13. A. Borovsky, A. P. Saygin, E. Bates, N. Dronkers, Lesion correlates of conversational speech production deficits. Neuropsychologia 45, 2525–2533 (2007).

14. P. Hagoort, On Broca, brain, and binding: a new framework. Trends Cogn. Sci. 9, 416–423 (2005).

15. C. Pallier, A.-D. Devauchelle, S. Dehaene, Cortical representation of the constituent structure of sentences. Proc. Natl. Acad. Sci. U. S. A. 108, 2522–2527 (2011).

16. P. Hagoort, D. Poeppel, “The infrastructure of the language-ready brain” in Language, Music, and the Brain: A Mysterious Relationship, M. A. Arbib, Ed. (The MIT Press, 2013), pp. 233–255.

17. W. Matchin, G. Hickok, The cortical organization of syntax. Cereb. Cortex 30, 1481–1498 (2020).

18. E. F. Chang, G. Kurteff, S. M. Wilson, Selective interference with syntactic encoding during sentence production by direct electrocortical stimulation of the inferior frontal gyrus. J. Cogn. Neurosci. 30, 411– 420 (2018).

19. M. Riva, S. M. Wilson, R. Cai, A. Castellano, K. M. Jordan, R. G. Henry, M. L. Gorno Tempini, M. S. Berger, E. F. Chang, Evaluating syntactic comprehension during awake intraoperative cortical stimulation mapping. J. Neurosurg. 138, 1403–1410 (2023).

20. N. T. Sahin, S. Pinker, S. S. Cash, D. Schomer, E. Halgren, Sequential processing of lexical, grammatical, and phonological information within Broca’s area. Science 326, 445–449 (2009).

21. A. Flinker, A. Korzeniewska, A. Y. Shestyuk, P. J. Franaszczuk, N. F. Dronkers, R. T. Knight, N. E. Crone, Redefining the role of Broca’s area in speech. Proc. Natl. Acad. Sci. U. S. A. 112, 2871–2875 (2015).

22. S. L. Thompson-Schill, M. D’Esposito, G. K. Aguirre, M. J. Farah, Role of left inferior prefrontal cortex in retrieval of semantic knowledge: a reevaluation. Proc. Natl. Acad. Sci. U. S. A. 94, 14792–14797 (1997).

23. J. M. Novick, J. C. Trueswell, S. L. Thompson-Schill, Cognitive control and parsing: reexamining the role of Broca’s area in sentence comprehension. Cogn. Affect. Behav. Neurosci. 5, 263–281 (2005).

24. E. Koechlin, T. Jubault, Broca’s area and the hierarchical organization of human behavior. Neuron 50, 963–974 (2006).

25. C. Rogalsky, G. Hickok, The role of Broca’s area in sentence comprehension. J. Cogn. Neurosci. 23, 1664–1680 (2011).

26. W. T. Fitch, M. D. Martins, Hierarchical processing in music, language, and action: Lashley revisited. Ann. N. Y. Acad. Sci. 1316, 87–104 (2014).

27. E. K. Miller, J. D. Cohen, An integrative theory of prefrontal cortex function. Annu. Rev. Neurosci. 24, 167–202 (2001).

28. S. A. Bunge, I. Kahn, J. D. Wallis, E. K. Miller, A. D. Wagner, Neural circuits subserving the retrieval and maintenance of abstract rules. J. Neurophysiol. 90, 3419–3428 (2003).

29. E. Fedorenko, A. A. Ivanova, T. I. Regev, The language network as a natural kind within the broader landscape of the human brain. Nat. Rev. Neurosci. 25, 289–312 (2024).

30. E. Fedorenko, I. A. Blank, Broca’s area is not a natural kind. Trends Cogn. Sci. 24, 270–284 (2020).

31. D. Badre, A. D. Wagner, Left ventrolateral prefrontal cortex and the cognitive control of memory. Neuropsychologia 45, 2883–2901 (2007).

32. A. D. Wagner, E. J. Paré-Blagoev, J. Clark, R. A. Poldrack, Recovering meaning: left prefrontal cortex guides controlled semantic retrieval. Neuron 31, 329–338 (2001).

33. E. Fedorenko, J. Duncan, N. Kanwisher, Language-selective and domain-general regions lie side by side within Broca’s area. Curr. Biol. 22, 2059–2062 (2012).

34. F. R. Willett, E. M. Kunz, C. Fan, D. T. Avansino, G. H. Wilson, E. Y. Choi, F. Kamdar, M. F. Glasser, L. R. Hochberg, S. Druckmann, K. V. Shenoy, J. M. Henderson, A high-performance speech neuroprosthesis. Nature 620, 1031–1036 (2023).

35. M. Papoutsi, J. A. de Zwart, J. M. Jansma, M. J. Pickering, J. A. Bednar, B. Horwitz, From phonemes to articulatory codes: an fMRI study of the role of Broca’s area in speech production. Cereb. Cortex 19, 2156–2165 (2009).

36. M. A. Long, K. A. Katlowitz, M. A. Svirsky, R. C. Clary, T. M. Byun, N. Majaj, H. Oya, M. A. Howard, J. D. W. Greenlee, Functional Segregation of Cortical Regions Underlying Speech Timing and Articulation. Neuron 89, 1187–1193 (2016).

37. E. Fedorenko, T. L. Scott, P. Brunner, W. G. Coon, B. Pritchett, G. Schalk, N. Kanwisher, Neural correlate of the construction of sentence meaning. Proc. Natl. Acad. Sci. U. S. A. 113, E6256–E6262 (2016).

38. I. M. White, S. P. Wise, Rule-dependent neuronal activity in the prefrontal cortex. Exp. Brain Res. 126, 315–335 (1999).

39. D. J. Freedman, M. Riesenhuber, T. Poggio, E. K. Miller, Categorical representation of visual stimuli in the primate prefrontal cortex. Science 291, 312–316 (2001).

40. J. D. Wallis, K. C. Anderson, E. K. Miller, Single neurons in prefrontal cortex encode abstract rules. Nature 411, 953–956 (2001).

41. F. A. Mansouri, K. Matsumoto, K. Tanaka, Prefrontal cell activities related to monkeys’ success and failure in adapting to rule changes in a Wisconsin Card Sorting Test analog. J. Neurosci. 26, 2745–2756 (2006).

42. M. F. Glasser, T. S. Coalson, E. C. Robinson, C. D. Hacker, J. Harwell, E. Yacoub, K. Ugurbil, J. Andersson, C. F. Beckmann, M. Jenkinson, S. M. Smith, D. C. Van Essen, A multi-modal parcellation of human cerebral cortex. Nature 536, 171–178 (2016).

43. E. Fedorenko, P.-J. Hsieh, A. Nieto-Castañón, S. Whitfield-Gabrieli, N. Kanwisher, New method for fMRI investigations of language: defining ROIs functionally in individual subjects. J. Neurophysiol. 104, 1177–1194 (2010).

44. T. L. Scott, J. Gallée, E. Fedorenko, A new fun and robust version of an fMRI localizer for the frontotemporal language system. Cogn. Neurosci. 8, 167–176 (2017).

45. A. LeBel, L. Wagner, S. Jain, A. Adhikari-Desai, B. Gupta, A. Morgenthal, J. Tang, L. Xu, A. G. Huth, A natural language fMRI dataset for voxelwise encoding models. Sci. Data 10, 555 (2023).

46. J. L. Ji, J. Demšar, C. Fonteneau, Z. Tamayo, L. Pan, A. Kraljič, A. Matkovič, N. Purg, M. Helmer, S. Warrington, A. Winkler, V. Zerbi, T. S. Coalson, M. F. Glasser, M. P. Harms, S. N. Sotiropoulos, J. D. Murray, A. Anticevic, G. Repovš, QuNex-An integrative platform for reproducible neuroimaging analytics. Front. Neuroinform. 17, 1104508 (2023).

47. Y. H. Ali, K. Bodkin, M. Rigotti-Thompson, K. Patel, N. S. Card, B. Bhaduri, S. R. Nason-Tomaszewski, D. M. Mifsud, X. Hou, C. Nicolas, S. Allcroft, L. R. Hochberg, N. Au Yong, S. D. Stavisky, L. E. Miller, D. M. Brandman, C. Pandarinath, BRAND: a platform for closed-loop experiments with deep network models. J. Neural Eng. 21, 026046 (2024).

48. N. Y. Masse, B. Jarosiewicz, J. D. Simeral, D. Bacher, S. D. Stavisky, S. S. Cash, E. M. Oakley, E. Berhanu, E. Eskandar, G. Friehs, L. R. Hochberg, J. P. Donoghue, Non-causal spike filtering improves decoding of movement intention for intracortical BCIs. J. Neurosci. Methods 236, 58–67 (2014).

49. S. R. Nason, A. K. Vaskov, M. S. Willsey, E. J. Welle, H. An, P. P. Vu, A. J. Bullard, C. S. Nu, J. C. Kao, K. V. Shenoy, T. Jang, H.-S. Kim, D. Blaauw, P. G. Patil, C. A. Chestek, A low-power band of neuronal spiking activity dominated by local single units improves the performance of brain-machine interfaces. Nat. Biomed. Eng. 4, 973–983 (2020).

50. C. J. Clopper, E. S. Pearson, The use of confidence or fiducial limits illustrated in the case of the binomial. Biometrika 26, 404–413 (1934).

51. E. Fedorenko, M. K. Behr, N. Kanwisher, Functional specificity for high-level linguistic processing in the human brain. Proc. Natl. Acad. Sci. U. S. A. 108, 16428–16433 (2011).

52. I. Blank, N. Kanwisher, E. Fedorenko, A functional dissociation between language and multiple-demand systems revealed in patterns of BOLD signal fluctuations. J. Neurophysiol. 112, 1105–1118 (2014).

53. E. M. Palmer, M. J. Van Wert, T. S. Horowitz, J. M. Wolfe, Measuring the time course of selection during visual search. Atten. Percept. Psychophys. 81, 47–60 (2019).

